# A *Drosophila biarmipes* genome enables lineage-specific population genomics of *D. subpulchrella* and *D. suzukii*

**DOI:** 10.64898/2026.12.18.775159

**Authors:** Airi Sato, Junhui Peng, Nicolas Svetec, Yutaro Tanaka, Alice Gadau, Erich D. Jarvis, Aya Takahashi, Li Zhao

## Abstract

*Drosophila suzukii* is a global pest of ripening fruit, whereas its sister species *D. subpulchrella* shares the serrated ovipositor that enables oviposition in ripening fruit but remains largely restricted to its native East Asian range. This contrast allows lineage-specific changes associated with pest ecology to be separated from evolutionary changes shared by both species. We sequenced and assembled near-chromosome-level genomes of *D. biarmipes*, *D. subpulchrella*, and *D. suzukii* from PacBio long reads. We also collected 47 *D. subpulchrella* iso-female strains in Japan, pooled and sequenced one female from each strain, and compared this population with four Japanese *D. suzukii* populations. *D. subpulchrella* had a smaller long-term effective population size, and its ratio of nonsynonymous to synonymous diversity was 15–20% higher, consistent with less efficient purifying selection. Using *D. biarmipes* to assign substitutions to lineages and excluding sites still polymorphic in the other species, we estimated that approximately 70% of amino-acid substitutions were adaptive on each lineage. Genes with lineage-specific adaptive signals overlapped between the two species more often than expected, and many candidates recur across *Drosophila*. Thus, a genome-wide excess of adaptive protein evolution does not distinguish the invasive species. Chemosensory genes instead carried 23% more nonsynonymous substitutions on the *D. suzukii* lineage than expected from the genome-wide lineage ratio. Ionotropic-receptor groups expressed in gustatory neurons accounted for most of this excess. These results point to taste and substrate-choice pathways, rather than a general acceleration of protein adaptation, as candidates for the ecological divergence of *D. suzukii*.

## Introduction

The spotted-wing drosophila, *Drosophila suzukii*, has become an economically damaging invasive pest of fresh fruit worldwide (Hauser 2011; Walsh et al. 2011; Cini, Ioriatti, and Anfora 2012; Asplen et al. 2015). Unlike most drosophilids, which oviposit primarily in decaying or overripe fruit, *D. suzukii* possesses a highly sclerotized and serrated ovipositor that enables females to penetrate the skin of ripening fruits and deposit eggs before harvest. This novel ecological strategy allows larvae to develop within marketable fruit and causes substantial economic losses in crops such as cherries, berries, grapes, and stone fruits. Since its global expansion from its native East Asian range, *D. suzukii* has been widely used as a model for studying the evolution of pestiferous traits, biological invasions, and rapid ecological adaptation (Chiu et al. 2013; Keesey, Knaden, and Hansson 2015; Ometto et al. 2013; Ramasamy et al. 2016; Hickner et al. 2016; Karageorgi et al. 2017; Durkin et al. 2021; Dweck et al. 2021; Sato et al. 2021; Xue and Dweck 2026; Wang et al. 2022).

Understanding the evolutionary origins of the unique biology of *D. suzukii* requires a comparative framework involving its closest relatives. *D. subpulchrella* is particularly informative because it is the most closely related sister species of *D. suzukii*; the two species diverged 2–3 million years ago (Takamori et al. 2006; Kim et al. 2021; Gadau et al. 2026), and share many morphological and ecological characteristics (Durkin et al. 2021; Tanaka et al. 2022; Sato, Yew, and Takahashi 2024; Matsuo 2025). Although *D. subpulchrella* shares the derived trait of an enlarged, serrated ovipositor and the capacity to use ripening fruit (Atallah et al. 2014; Polidori and Wurdack 2019; Crava et al. 2020; Durkin et al. 2021), it does not show the strong preference for ripening fruit seen in *D. suzukii* (Durkin et al. 2021). It has not become a globally invasive agricultural pest and remains largely restricted to its native region in East Asia. This contrast presents a valuable opportunity to investigate the specific genetic and behavioral changes that contributed to the pest status of *D. suzukii*.

The transition to fresh-fruit exploitation in *D. suzukii* involved changes in sensory systems, host preference, and oviposition behavior (Dweck et al. 2021; Guo et al. 2020; Karageorgi et al. 2017; Keesey et al. 2022; Keesey, Knaden, and Hansson 2015; Wang et al. 2022). Nevertheless, many of these traits are shared to varying degrees with *D. subpulchrella*, suggesting that key components of the fresh-fruit niche evolved prior to the divergence of the two species (Durkin et al. 2021; Gadau et al. 2026; Polidori and Wurdack 2019; Sato, Yew, and Takahashi 2024). Therefore, distinguishing ancestral traits from lineage-specific adaptations requires a detailed understanding of genomic variation within *D. subpulchrella*. Such information can help identify evolutionary innovations unique to *D. suzukii* while also providing insight into the broader processes that shape ecological specialization in the *suzukii* species subgroup.

In *D. suzukii*, population genomic studies have revealed signatures of recent invasion, migration, local adaptation, and demographic expansion (Adrion et al. 2014; Fraimout et al. 2017; Lewald et al. 2021). Population genomic data have also helped reveal rapidly evolving genes that may facilitate recent adaptation and expansion (Durkin et al. 2021; Lewald et al. 2021). In contrast, comparable genomic resources and population-level analyses remain limited for *D. subpulchrella*. As a result, fundamental aspects of its evolutionary properties, such as levels of genetic diversity and the genomic consequences of adaptation, remain poorly understood.

Distinguishing changes shared by *D. suzukii* and *D. subpulchrella* from changes specific to either lineage requires an outgroup. *D. biarmipes*, another member of the *suzukii* species subgroup, diverged from *D. suzukii* about 6–9 million years ago (Fig. 1A), compared with 2–3 million years for *D. subpulchrella* (Durkin et al. 2021). Unlike *D. suzukii* and *D. subpulchrella*, *D. biarmipes* cannot puncture the skin of ripe fruit (Atallah et al. 2014; Durkin et al. 2021). Like *D. subpulchrella*, it lays eggs on both ripe and rotten fruit, which suggests that the preference of *D. suzukii* for ripe fruit evolved gradually (Durkin et al. 2021; Karageorgi et al. 2017). In laboratory assays, *D. biarmipes* also prefers soft and sugar-containing substrates, whereas *D. suzukii* prefers stiff substrates and shows no preference for sucrose (Durkin et al. 2021). To extend these comparisons to the genome level, we used *D. biarmipes* as an outgroup to infer which substitutions arose in each lineage. However, the existing short-read assembly (Dbia_2.0) was fragmented and lacked chromosome assignments (Chen et al. 2014). We therefore generated a near-chromosome-level assembly of *D. biarmipes* to compare chromosome structure across the subgroup.

**Figure 1.**
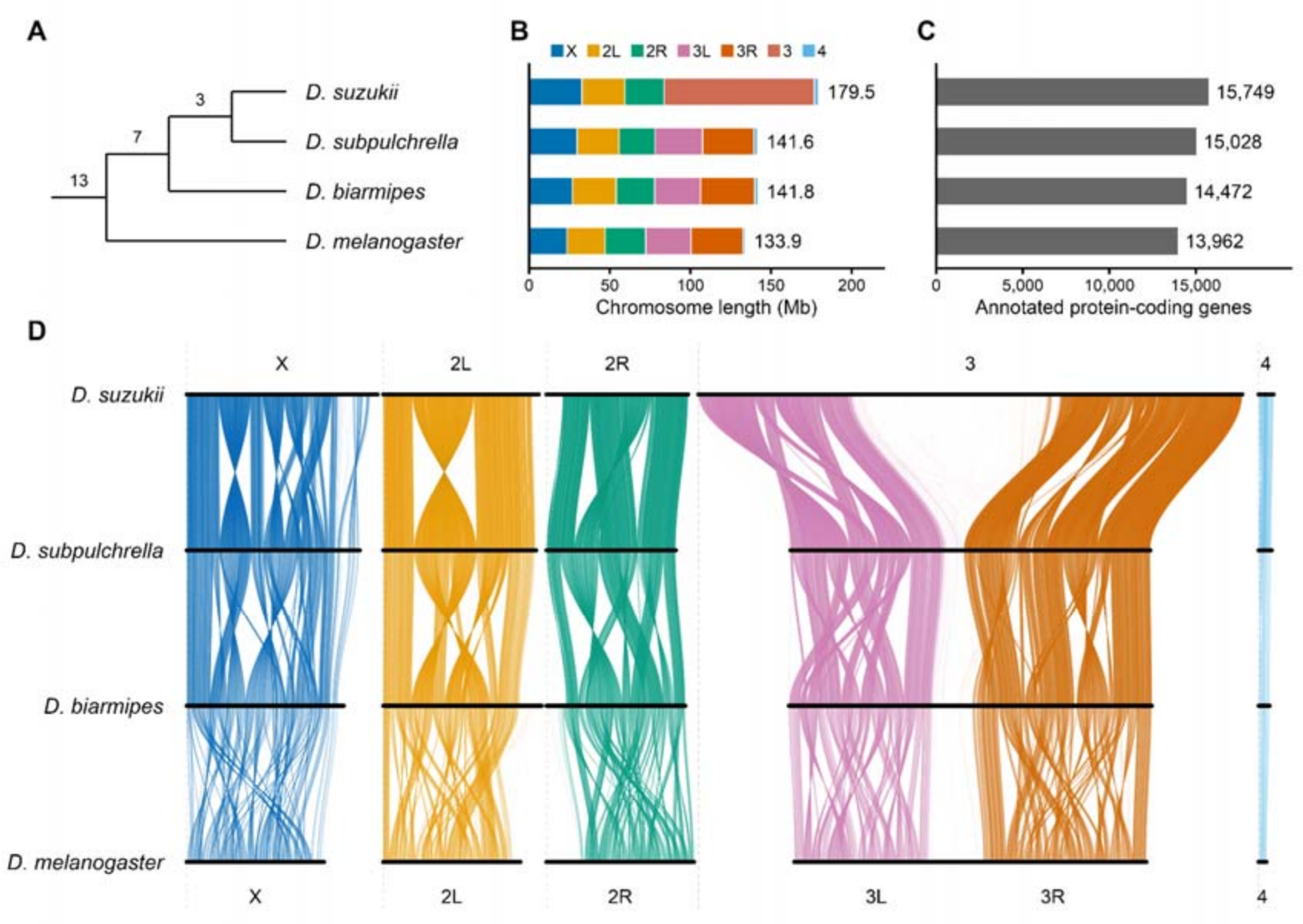
Phylogenetic relationships, genome content, and chromosome-scale synteny among four *Drosophila* species. (A) Phylogenetic relationships among *D. suzukii*, *D. subpulchrella*, *D. biarmipes*, and *D. melanogaster*. Numbers indicate estimated divergence times in millions of years (Suvorov et al. 2022); branch lengths are schematic and are not proportional to time. (B) Combined lengths of the major chromosomes and chromosome scaffolds shown in panel D, colored by chromosome group. Chromosome 3 is shown as a combined sequence in *D. suzukii*, whereas 3L and 3R are distinguished in the other species. (C) Numbers of protein-coding genes across each complete reference assembly, based on the corresponding NCBI-distributed annotations. (D) Chromosome-scale synteny. Black horizontal lines represent chromosomes or major chromosome scaffolds, with lengths proportional to sequence length. Links connect syntenic alignment blocks between adjacent species. Links involving *D. suzukii* chromosome 3 are colored according to the corresponding *D. subpulchrella* chromosome arm. Links between different chromosomes or chromosome arms were excluded. Chromosome 3 regions are centered within a common display interval, and chromosome orientations were adjusted for visualization. The *D. suzukii* assembly used throughout this figure is CBGP_Dsuzu_IsoJpt1.0 (GCF_043229965.1).

In this study, we sequenced and assembled near-chromosome-level genomes of *D. suzukii*, *D. subpulchrella* and *D. biarmipes* from PacBio long reads; the *D. subpulchrella* assembly was described previously by (Durkin et al. 2021) and later annotated by NCBI. We also sequenced a pooled sample of 47 *D. subpulchrella* iso-female strains from Japan, which is part of the native range of both species, and compared it with published pooled sequencing data from four Japanese *D. suzukii* populations (Olazcuaga et al. 2020; Feng et al. 2024). We first establish background genomic and demographic differences by comparing genome structure, transposable-element content, genetic diversity, long-term effective population size, and differentiation among *D. suzukii* populations. We then use *D. biarmipes* as an outgroup to assign substitutions to the *D. suzukii* and *D. subpulchrella* lineages, exclude fixed differences still polymorphic in the other species, and identify genes with lineage-specific signals of adaptive protein evolution. This design separates broad evolutionary differences between the species from *D. suzukii* candidates plausibly related to invasion. We find that *D. subpulchrella* has a smaller long-term effective population size and more segregating amino-acid variation, whereas the genome-wide proportion of adaptive amino-acid substitutions is similar on the two lineages. The clearest *D. suzukii*-specific signal occurs in chemosensory genes, especially ionotropic-receptor groups associated with gustation. We also identify shared and lineage-specific changes in gene copy number, including an expansion of *yellow-d* in the common ancestor of the two species and a *D. subpulchrella*-specific duplication of the mechanosensory channel gene *inactive* (*iav*).

## Results

### Near-Chromosome-level genome assembly of *D. biarmipes* and sister species

To facilitate comparative genomic analyses within the *suzukii* species subgroup, we generated a near-chromosome-level reference genome assembly for *D. biarmipes* from a single fly using PacBio HiFi long-read sequencing and hifiasm. The resulting assembly, RU_DBia_V1.1 (NCBI RefSeq accession GCF_025231255.1), spanned 193.6 Mb and comprised six chromosome-scale sequences corresponding to chromosomes X, 2L, 2R, 3L, 3R, and 4, together with 45 unplaced scaffolds. The assembly showed high contiguity, with a scaffold N50 of 26.9 Mb and an L50 of four scaffolds (Fig. S1). Genome completeness was also high, with 99.8% complete BUSCO genes, including 99.6% single-copy and 0.3% duplicated BUSCOs, based on the diptera_odb10 lineage dataset (Simão et al. 2015) (Table S1). This resource enables the use of *D. biarmipes* to infer derived alleles in studies of *D. suzukii* and *D. subpulchrella*, as well as other comparative studies. NCBI Annotation Release 103 of this assembly identifies 17,058 genes and pseudogenes, including 14,472 protein-coding genes, 2,208 non-coding genes, and 373 pseudogenes (Fig. S1).

This assembly complements two other near-chromosome-level assemblies generated by our laboratory. Dsuz_RU_1.0 for *D. suzukii* (GCF_037355615.1) spans 178.74 Mb in 28 scaffolds, with scaffold and contig N50 values of 26.75 Mb. Its RefSeq annotation contains 16,336 genes and pseudogenes, including 14,395 protein-coding genes, and has a BUSCO completeness of 98.8%. Following the release of the independently generated CBGP_Dsuzu_IsoJpt1.0 assembly (GCF_043229965.1) (Camus et al. 2025), NCBI reclassified Dsuz_RU_1.0 as a previous RefSeq assembly. CBGP_Dsuzu_IsoJpt1.0 spans 282.30 Mb in 54 scaffolds and has scaffold and contig N50 values of 32.72 and 6.32 Mb, respectively. Its annotation contains 18,239 genes and pseudogenes, including 15,749 protein-coding genes, and has a BUSCO completeness of 99.5%. Although the two *D. suzukii* annotations contain broadly comparable numbers of genes, CBGP_Dsuzu_IsoJpt1.0 includes substantially more heterochromatic sequence and represents chromosome 3 as a single chromosome-scale sequence containing regions homologous to both 3L and 3R. Although we report Dsuz_RU_1.0 here, we primarily used the independently generated CBGP_Dsuzu_IsoJpt1.0 assembly as the *D. suzukii* reference for the population-genomic and genome-synteny analyses because it was derived from a Japanese strain, matching the geographic origin of the population samples analyzed here.

RU_Dsub_v1.1 for *D. subpulchrella* (GCF_014743375.2) spans 265.15 Mb in 299 scaffolds and has a scaffold N50 of 11.59 Mb. Its annotation contains 17,912 genes and pseudogenes, including 15,028 protein-coding genes, and has a BUSCO completeness of 99.8%. The genome of RU_Dsub_v1.1 was described by our lab (Durkin et al. 2021) and is now the NCBI RefSeq reference assembly for *D. subpulchrella*. Together, these resources allow *D. biarmipes* to be used to infer derived alleles in comparisons between *D. suzukii* and *D. subpulchrella* and support further comparative analyses within the subgroup.

### Chromosome synteny in the *suzukii* species subgroup

To compare genome structure among *D. suzukii*, *D. subpulchrella*, *D. biarmipes* and *D. melanogaster*, we aligned the genomes of species adjacent in the phylogeny at the protein level with PROmer and joined the one-to-one alignment blocks into collinear segments (Methods). Chromosome-arm homology was conserved: 99.78% of the sequence aligned between the major chromosomes of *D. suzukii* and *D. subpulchrella* lay on the homologous Muller element (99.85% for *D. subpulchrella*–*D. biarmipes* and 99.75% for *D. biarmipes*–*D. melanogaster*; Fig. 1). Rearrangements therefore occurred almost entirely within Muller elements. Within Muller elements, the alignments formed 59 collinear segments separated by 53 breakpoints between *D. suzukii* and *D. subpulchrella* (4.0 per 10 Mb), 76 segments and 70 breakpoints between *D. subpulchrella* and *D. biarmipes* (5.3 per 10 Mb), and 194 segments and 189 breakpoints between *D. biarmipes* and *D. melanogaster* (15.5 per 10 Mb). The X chromosome ranked first or second in breakpoint density in each species comparison. In the *D. suzukii*–*D. subpulchrella* comparison, the X chromosome had 6.1 breakpoints per 10 Mb, compared with 0.8–7.5 across the autosomal arms. The corresponding values were 6.6 versus 3.1–7.1 for *D. subpulchrella*–*D. biarmipes* and 20.7 versus 10.7–18.9 for *D. biarmipes*–*D. melanogaster*.

With *D. biarmipes* as the outgroup, 33 of the 53 *D. suzukii*–*D. subpulchrella* breakpoints were assigned to the *D. subpulchrella* lineage, 19 to the *D. suzukii* lineage, and one could not be assigned (two-sided binomial test, P = 0.07). Six of the 33 *D. subpulchrella*-lineage breakpoints are the ends of three inversions that are still polymorphic in our *D. subpulchrella* population sample (X, 6.6 Mb; 3L, 17.4 Mb; 2R, 0.24 Mb; Methods). These six breakpoints are differences between the sequenced strains, not fixed differences between the species.

The largest *D. suzukii* region without synteny is the center of chromosome 3 in the CBGP_Dsuzu_IsoJpt1.0 assembly (27–62 Mb; (Camus et al. 2025)). In this region, 74% of the sequence is annotated as TEs, and gene density is 15.8 genes per Mb (compared to 111–115 in the flanking regions). Most of this region was masked before alignment and therefore could not align. In an alignment without masking, at least 14% of the region matched *D. subpulchrella* sequence and at least 32% matched our earlier *D. suzukii* assembly, Dsuz_RU_1.0 (54–56% and 72–80% for the flanking regions). In both cases, almost all matches were on unplaced scaffolds. The region is therefore largely missing from the chromosomes of both of our assemblies, including the one from the same species. Its lack of synteny thus reflects, at least in part, differences in how repeat-rich sequences were assembled.

### Population genomes of D. subpulchrella and D. suzukii

Population genomic studies of *D. suzukii* have described its invasion history, migration and local adaptation (Adrion et al. 2014; Olazcuaga et al. 2020; Lewald et al. 2021; Feng et al. 2024), but comparable population data for *D. subpulchrella* are still lacking. We therefore collected 47 iso-female strains of *D. subpulchrella* in Japan (Fig. 2A), pooled one female from each strain (94 haploid genomes) (Table S2) and sequenced the pool to 97.7 million pairs of 150-bp reads (29.3 Gb, about 110-fold coverage of the 265-Mb reference assembly; Fig. 2A, Table S3). To directly compare this population to the *D. suzukii* population generated in Japan, we compared this population with four populations from Japan that have been sequenced previously (Olazcuaga et al. 2020; Feng et al. 2024) (Table S3).

**Figure 2.**
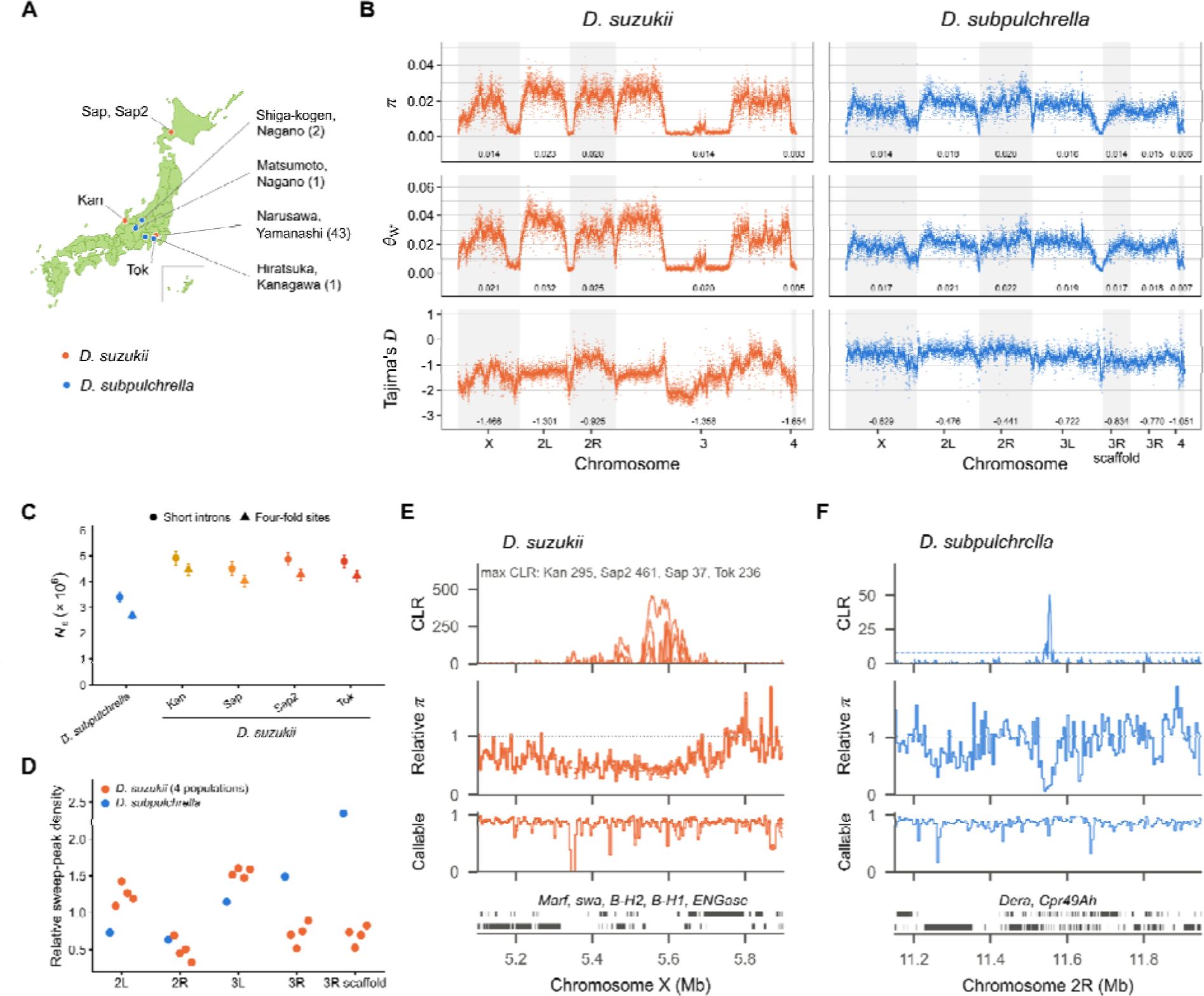
Population sampling, genetic diversity, effective population size, and selective-sweep signals in *D. suzukii* and *D. subpulchrella*. (A) Sampling locations of the four Japanese *D. suzukii* populations and the strains included in the pooled *D. subpulchrella* sample. Numbers in parentheses indicate the number of *D. subpulchrella* strains from each locality. (B) Genome-wide nucleotide diversity (π), Watterson’s θ (θ_W_), and Tajima’s *D* in *D. suzukii* (left) and *D. subpulchrella* (right). Points represent estimates from nonoverlapping 20-kb windows; *D. suzukii* values are means across the four populations, restricted to windows with finite estimates in all four. Lines show centered rolling means of 25 windows (nominally 500 kb), calculated independently within each chromosome or scaffold. Numbers beneath each track indicate mean window estimates for each chromosome or segment. Y-axis limits were determined using windows at or above the sample- and chromosome-class-specific fifth percentile of the number of passed polymorphic loci. Estimates outside the displayed range were retained in all calculations. The *D. subpulchrella* X chromosome, 2L, and 3L were reversed for display to match the synteny figure (Fig. 1). (C) Diversity-based effective population size, estimated from autosomal θ_W_ assuming a mutation rate of 3.3 × 10^-9^ per site per generation. Circles and triangles represent estimates from short introns and fourfold-degenerate sites, respectively. Error bars show 95% block-bootstrap confidence intervals. (D) Selective-sweep peak density per megabase, normalized to the sample-specific mean across autosomal arms 2L, 2R, 3L, and 3R. Each point represents one sample. (E, F) Representative selective-sweep regions on the *D. suzukii* X chromosome and *D. subpulchrella* chromosome arm 2R, respectively. Tracks show the SweepFinder2 composite likelihood ratio (CLR), relative π, the callable-site fraction, and annotated gene positions. Dashed horizontal lines indicate sample-specific CLR thresholds; dotted lines indicate relative π = 1. In panel E, curves represent the four *D. suzukii* populations, and their maximum CLR values are listed above the track. Relative π is normalized to the corresponding autosomal-arm mean. Selected genes near the peaks are labeled.

Our *D. subpulchrella* pool contained no detectable *D. suzukii* DNA. The *D. suzukii* Tok pool contained 1.7% *D. subpulchrella* DNA (95% CI: 1.66–1.76%), with similar contributions across chromosomes, including the dot chromosome (1.58%), and 1.15% in the mitochondrial genome. This corresponds to approximately one *D. subpulchrella* female among 50 flies and is consistent with the detection of *D. subpulchrella* DNA in this sample by Feng et al. (2024). This contribution increases diversity at fourfold-degenerate sites in Tok by approximately 1% for π and 2% for θ_W_. The other three *D. suzukii* pools showed no evidence of *D. subpulchrella* DNA (dot chromosome ≤0.04%; mitochondrial genome ≤0.012%).

Substantial polymorphism was shared between the species. Among fixed differences at autosomal four-fold degenerate sites assigned to the *D. subpulchrella* lineage using *D. biarmipes* for polarization, 33.0–33.8% were polymorphic in the Kan, Sap, and Sap2 *D. suzukii* pools; Tok was excluded because it contained *D. subpulchrella* DNA. Conversely, 23.6–23.9% of substitutions assigned to the *D. suzukii* lineage were polymorphic in *D. subpulchrella*. Shared variants were 6.2–6.6-fold more frequent than expected. Their ratio of nonsynonymous to synonymous changes per site (0.08–0.10) was close to π_N_/π_S_ (0.07–0.08) and lower than that of all fixed differences (0.20–0.22) (Fig. S5c). Most of these sites are therefore likely to be polymorphic in both species, with shared alleles either retained from their common ancestor through incomplete lineage sorting or exchanged through gene flow after the species split (Garrigan et al. 2012).

Mitochondrial divergence was lower compared to nuclear divergence. At 1,363 four-fold degenerate sites in the 13 mitochondrial protein-coding genes, the mean divergence of *D. subpulchrella* reads from the *D. suzukii* mitochondrial genome was 3.6%, compared with 8.4% at approximately 2.5 million autosomal four-fold degenerate sites. Across the mitochondrial genome, only 105 of 15,942 positions (0.66%) were fixed differences, consistent with published *D. subpulchrella* COI sequences that are 98.9–99.1% identical to *D. suzukii*. Because mitochondrial DNA generally evolves faster than or at least similar rate as nuclear DNA in *Drosophila* (Powell et al. 1986), this unusually low divergence is consistent with mitochondrial introgression following the species split, potentially facilitated by incomplete reproductive isolation.

### Genome-wide patterns of nucleotide diversity and the site frequency spectrum

To compare genetic variation and the allele-frequency spectrum between *D. subpulchrella* and *D. suzukii*, we examined nucleotide diversity (π), Watterson’s θ (θ_W_), and Tajima’s *D* across nonoverlapping 20-kb windows (Fig 2B; Table S4). These genome-wide diversity profiles showed a consistent, though chromosome-dependent contrast between the two species. Mean π was lower in the composite *D. subpulchrella* sample than in the four Japanese *D. suzukii* populations on 2L (0.018 versus ∼0.022), but similar on 2R (0.020 versus 0.020–0.021) and X (0.014 versus 0.014–0.015). On chromosome 4, π was higher in *D. subpulchrella* (0.006 versus 0.003–0.004). Mean θ_W_ was lower in *D. subpulchrella* on 2L (0.021 versus 0.031–0.034), 2R (0.022 versus 0.024–0.026), and X (0.017 versus 0.019–0.021), but higher on chromosome 4 (0.007 versus 0.005–0.006). Both π and θ_W_ varied markedly along the chromosomes, with lower values near putative centromeres, consistent with observations in other species (Begun et al. 2007). Beyond the putative pericentromeric regions of chromosome 3, *D. suzukii* generally exhibited higher π and θ_W_ than *D. subpulchrella*. This difference was partly obscured in chromosome-wide averages because the continuous *D. suzukii* chromosome 3 assembly included broad, low-diversity regions around the putative centromere. Mean Tajima’s *D* values were negative on every chromosome in all samples and were consistently more negative in *D. suzukii*. On 2L, means were −0.476 in *D. subpulchrella* versus −1.397 to −1.208 in *D. suzukii*; on 2R, they were −0.441 versus −1.028 to −0.765. The corresponding values were −0.629 versus −1.593 to −1.130 on X and −1.051 versus −1.782 to −1.417 on chromosome 4. These values indicate an excess of low-frequency variants in both species, with a stronger skew in the sampled *D. suzukii* populations. The stronger skew in the sampled *D. suzukii* populations is consistent with more pronounced recent population expansion, although linked selection and sample composition could also contribute. The four *D. suzukii* populations showed broadly similar chromosome-scale patterns of genetic variation, despite differences among populations in θ_W_ and Tajima’s *D* (Fig. S2).

The small differences among the four populations of *D. suzukii* might be partly affected by sequencing depth, as θ_W_ depends on the number of low-frequency variants, and more low-frequency variants pass the minimum allele count when depth is higher. To remove this effect, we subsampled every site to 30 reads on the autosomes and 25 reads on the X chromosome and recomputed all statistics. At equal depth, autosomal θ_W_ of the four *D. suzukii* populations ranged only from 0.0172 to 0.0175 (0.0210–0.0234 at full depth in the same analysis), consistent with high gene flow among *D. suzukii* populations in Japan. θ_W_ of *D. subpulchrella* at equal depth was 0.0170. After standardizing sequencing depth, autosomal θ_W_ was similar between the species, although values remained slightly higher in *D. suzukii* than in the composite *D. subpulchrella* sample. Overall, nucleotide diversity was higher in *D. suzukii* in several genomic regions, while differences in θ_W_ were small after standardizing sequencing depth. Tajima’s *D* was consistently more negative in *D. suzukii*, indicating a stronger skew toward low-frequency variants.

We next measured differentiation among the four *D. suzukii* populations. Mean pairwise *F*_ST_ across 20-kb autosomal windows with finite estimates ranged from 0.0063 for Kan-Sap2 to 0.017 for Kan-Sap (Fig. S3; Table S4). Mean X-linked *F*_ST_ ranged from 0.010 to 0.027, with the same pairs showing the lowest and highest differentiation, respectively. For every population pair, mean *F*_ST_ was higher on the X chromosome than on the autosomes, as expected from the smaller effective population size of the X chromosome. Comparisons involving Sap showed higher differentiation than those among Kan, Sap2, and Tok, although Sap and Sap2 were both collected in Sapporo (in 2014 and 2019; Table S3). In a four-population analysis of window *F*_ST_, the Sap population was most different as the Sap branch was the longest in 74-97% of windows in each chromosome, and Sap2 was the population most similar to Kan, so sampling year does not explain the pattern well. The excess differentiation of Sap was 2.29 times larger on the X chromosome than on the autosomes (95% interval 2.12–2.48), more than the maximum of 1.78 expected from drift (Methods), which is consistent with related flies in this mostly male pool. Overall, *F*_ST_ results suggest that there are limited geographic differences among *D. suzukii* populations in Japan.

### Effective population size inferred from neutral diversity

To compare diversity-based effective population sizes among the samples, we estimated *N*_e_ from θ_W_ at autosomal short-intron sites (Fig. 2C, Table S5). The *D. subpulchrella* sample had the lowest estimate, with *N*_e_ = 3.41 × 10^6^ (95% block-bootstrap CI: 3.23–3.59 × 10^6^). Estimates for the four *D. suzukii* populations were higher: 4.92 × 10^6^ for Kan (95% CI: 4.64–5.19 × 10^6^), 4.51 × 10^6^ for Sap (4.25–4.77 × 10^6^), 4.88 × 10^6^ for Sap2 (4.61–5.15 × 10^6^), and 4.79 × 10^6^ for Tok (4.54–5.04 × 10^6^). We also estimated *N*_e_ using four-fold degenerate sites to assess sensitivity to the choice of putatively neutral sites. The *D. subpulchrella* estimate was 2.69 × 10^6^, whereas estimates for the *D. suzukii* populations ranged from 4.03 × 10^6^ to 4.47 × 10^6^.

Although four-fold-site estimates were lower in absolute magnitude than short-intron estimates, both measures showed that neutral diversity was consistently lower in the *D. subpulchrella* sample than in each of the four *D. suzukii* populations. This result was robust to the diversity estimator and read-depth threshold: diversity in *D. subpulchrella* was 16–31% lower at short-intron sites and 27–40% lower at four-fold sites, with nonoverlapping 95% confidence intervals in all comparisons. The magnitude of the deficit varied among chromosome arms. At four-fold sites, the ratio of *D. subpulchrella* to *D. suzukii* diversity was 0.86–0.90 on 2R, 0.78–0.84 on the X chromosome, 0.70–0.73 on 2L and 3L, 0.61–0.63 on 3R, and 0.48–0.49 on the 3R scaffold NW_023665577.1. Divergence from *D. biarmipes* was only 3–5% lower in *D. subpulchrella* and varied little among arms, indicating that differences in mutation rate cannot explain the much larger diversity deficits. Consistent with this conclusion, divergence-normalized diversity varied more among the autosomal arms of *D. subpulchrella* than among those of *D. suzukii*, with the strongest reduction on 3R. Because the *D. subpulchrella* sample combined strains collected from multiple Japanese locations and years, population structure may have increased its observed polymorphism and θ_W_-based effective population-size estimate relative to those of a single local population. The lower diversity of *D. subpulchrella* relative to the local *D. suzukii* populations is therefore likely conservative. Both species nevertheless have large effective population sizes, with a smaller estimated value for *D. subpulchrella*.

### Polymorphic inversions and recent selective sweeps

We screened the *D. subpulchrella* pool for polymorphic inversions using paired-end and split-read support, reads from the reference strain as a negative control, and whole-genome alignments for independent validation. Three inversions that arose on the *D. subpulchrella* lineage remain polymorphic in the pooled sample: a 6.6-Mb inversion on the X chromosome (9.93–16.51 Mb), a 17.4-Mb inversion on 3L (9.97–27.32 Mb), and a 0.24-Mb inversion on 2R (16.05–16.29 Mb), in *D. subpulchrella* coordinates (Table S6). The reference strain carries the derived arrangements, whereas part of the pool carries the ancestral arrangements shared with *D. suzukii* and *D. biarmipes*. Each breakpoint was independently supported by pooled-read pairs and whole-genome alignments. No inversion was detected on 3R. On the X chromosome, the inversion had an estimated frequency of 0.36 from read pairs and 0.38 from split reads (ancestral arrangement, 0.64 and 0.62). On 2R, the ten overlapping junction calls gave inversion frequencies of 0.73–0.90 (ancestral arrangement, 0.10–0.27). On 3L, the two read types disagreed: the inversion frequency was 0.53 from read pairs and 0.81 from split reads (ancestral arrangement, 0.47 and 0.19). The frequency of the 3L inversion is therefore uncertain, but both estimates show that the two arrangements are present in the pool (Table S6). Because short-read detection requires the minority arrangement at a frequency of approximately 10% or greater, rarer inversions may have remained undetected.

We then asked where the composite likelihood ratio (CLR) indicated recent selective sweeps and whether these regions contained genes with long-term signals of adaptive protein evolution. In *D. subpulchrella*, high-CLR sweep regions were most frequent on 3R and the 3R scaffold, with 1.49- and 2.35-fold more regions per scanned megabase, respectively, than the mean of the other autosomes. The corresponding relative frequencies in *D. suzukii* were 0.52–0.89 and 0.53–0.83 (Fig. 2D). These regions also had the lowest neutral diversity and the highest nonsynonymous-to-synonymous diversity ratio (π_N_/π_S_) in *D. subpulchrella*. Although repeated selective sweeps could explain these patterns, low recombination could produce similar effects and was not incorporated into our null model. The *D. suzukii* sweep with the largest CLR occurred on the X chromosome at 5.3–5.7 Mb, near *B-H1*, *B-H2*, *ENGase*, *Marf*, and *swa* (Fig. 2E); additional high-CLR regions occurred on chromosome 3 (Fig. S4a,b). In *D. subpulchrella*, the largest CLR signals occurred near *CoRest* on X (Fig. S4c), *Tep2* and *Myo28B1* on 2L (Fig. S4d), and *Cpr49Ah* and *Dera* on 2R (Fig. 2F). Genes within or immediately flanking high-CLR regions were not shared between the species more often than expected and were not preferentially genes with long-term signals of adaptive protein evolution.

### Genes with a significant MK test across species and populations

To identify candidate genes showing signals of adaptive protein evolution, we performed McDonald–Kreitman (MK) tests using population genomic data from the *D. subpulchrella* sample and four Japanese *D. suzukii* populations. For *D. subpulchrella*, polymorphism was compared with divergence from *D. suzukii*, *D. biarmipes*, and *D. melanogaster*; for *D. suzukii*, the corresponding comparisons used *D. subpulchrella*, *D. biarmipes*, and *D. melanogaster*. We considered a gene to show evidence of adaptive evolution when the MK Fisher’s exact test P < 0.01 and α > 0.

In *D. subpulchrella*, 720 genes showed significant evidence of adaptive protein evolution when divergence was measured relative to *D. suzukii*. The signal was robust across comparison species for 393 genes, which were significant in all three comparisons (Fig. 3A, Table S7). However, many signals depended on the species used to estimate divergence: 141 genes were significant only in the *D. suzukii* comparison, 169 only in the *D. biarmipes* comparison, and 963 only in the *D. melanogaster* comparison. An additional 59 genes were significant in both the *D. suzukii* and *D. biarmipes* comparisons, 127 in the *D. suzukii* and *D. melanogaster* comparisons, and 579 in the *D. biarmipes* and *D. melanogaster* comparisons. The strong dependence of MK-test significance on the comparison species suggests that signals of adaptive protein evolution vary across evolutionary timescales or lineages. This pattern is consistent with episodic selection for some genes, while also reflecting differences in divergence time and statistical power among comparisons.

**Figure 3.**
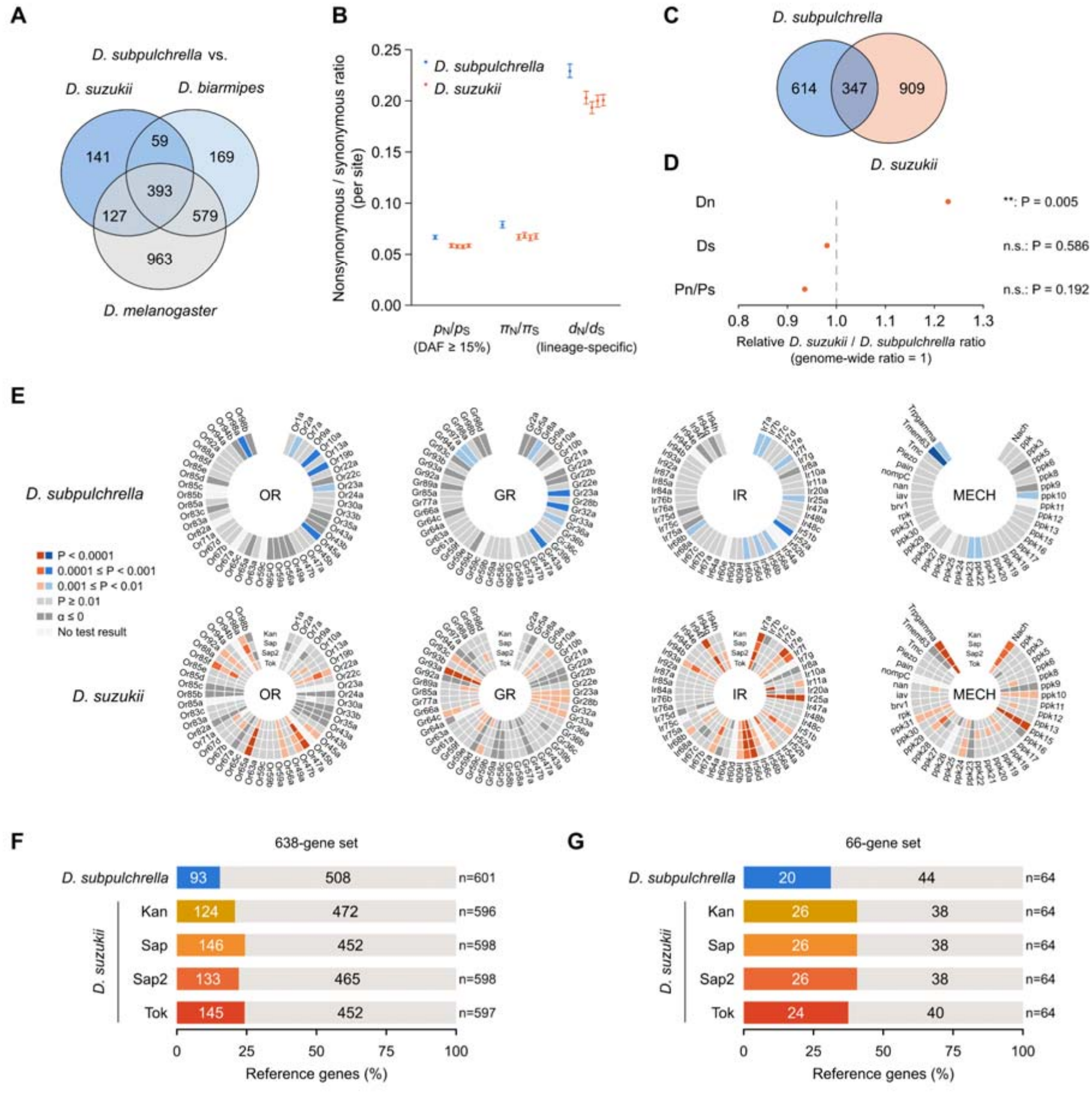
Adaptive protein evolution, purifying selection, and recurrent MK-positive genes. (A) Overlap among *D. subpulchrella* MK-positive genes identified using *D. suzukii*, *D. biarmipes*, or *D. melanogaster* to estimate divergence in unpolarized MK tests. Numbers indicate genes unique to or shared among comparisons. (B) Nonsynonymous-to-synonymous ratios for polymorphism (*p*_N_/*p*_S_ and π_N_/π_S_) and lineage-specific divergence (*d*_N_/*d*_S_). Blue denotes *D. subpulchrella* and orange denotes the four *D. suzukii* populations. (C) Overlap between polarized MK-positive genes on the two lineages, restricted to genes tested in both species. The *D. suzukii* set includes genes significant in at least one population. (D) Relative nonsynonymous divergence (Dn), synonymous divergence (Ds), and nonsynonymous-to-synonymous polymorphism ratio (Pn/Ps) in chemosensory genes. Values show the *D. suzukii* / *D. subpulchrella* ratio normalized to the corresponding genome-wide ratio; the dashed line indicates 1. Significance labels and *P*-values are shown (**: P < 0.01; n.s., not significant). (E) Polarized MK results for odorant receptor (OR), gustatory receptor (GR), ionotropic receptor (IR), and mechanosensory (MECH) genes. “No test result” indicates an unavailable result, including genes with an empty row or column in the MK table and genes without a corresponding entry in the analysis output. (F, G) Overlap of unpolarized MK-positive genes with the 638-gene (F) and 66-gene (G) reference sets from (Zhao and Begun 2017). Colored segments indicate MK-positive genes and gray segments indicate other testable reference genes. Bar lengths show percentages, numbers within bars show gene counts, and *n* indicates the total number of testable reference genes.

The signal was more consistent across *D. suzukii* populations. In comparisons with *D. subpulchrella*, the number of genes with a significant MK test ranged from 1,271 in Kan to 1,442 in Tok. The four populations collectively identified 1,982 genes, including 842 that were significant in all four populations (Fig. S5a, Table S7). Much smaller sets were unique to individual populations: 77 genes in Kan, 155 in Sap, 112 in Sap2, and 168 in Tok. Thus, most signals were shared across populations, and only a small subset appeared to reflect population-specific variation or small differences in the numbers of polymorphic and divergent sites, which affect statistical power.

We next asked whether the same genes were identified when *D. subpulchrella* and *D. suzukii* were treated reciprocally as the focal and comparison species, using direct ortholog assignments between them. Of the 720 *D. subpulchrella* genes with a significant MK test using *D. suzukii* as outgroup, 319 (44.3%) were also significant in at least one of the four *D. suzukii* populations when *D. subpulchrella* was used as outgroup (Fig. S5b, Table S8). Because both reciprocal tests use the same interspecific fixed differences, however, overlap does not demonstrate independent positive selection in both lineages. We therefore used *D. biarmipes* as an additional outgroup to polarize substitutions and performed lineage-specific MK tests.

### Polarized lineage-specific MK tests with *D. biarmipes* as an outgroup

Because reciprocal MK tests for *D. subpulchrella* and *D. suzukii* use the same fixed differences, they cannot determine which lineage accumulated the amino-acid substitutions. We therefore used *D. biarmipes* as an additional outgroup to polarize substitutions and performed lineage-specific MK tests. We excluded the 0.8–0.9% of codons for which the sister-species and outgroup states did not permit unambiguous polarization, and we removed lineage-assigned fixed differences whose derived allele was still polymorphic in the other species. After this filtering, 1,010 of 9,704 genes had a significant MK test on the *D. subpulchrella* lineage (derived-allele frequency ≥ 15%, P < 0.01, and α > 0, (Messer and Petrov 2013; Smith and Eyre-Walker 2002)). In *D. suzukii*, 920–946 of 9,375–9,583 genes were significant, depending on the population analyzed (Table S9, full list at Supplementary Data 1). Genome-wide estimates of the proportion of adaptive amino-acid substitutions were also similar: α was 0.710 (95% CI, 0.700–0.719) in *D. subpulchrella* and 0.703–0.714 in *D. suzukii*. Asymptotic estimates (Messer and Petrov 2013) that reduce the influence of slightly deleterious polymorphisms gave comparable values of 0.703 (95% CI, 0.691–0.713) and 0.682–0.695, respectively. Thus, both lineages show extensive adaptive protein evolution, with no large genome-wide difference in α.

Despite similar α estimates, purifying selection was less effective in *D. subpulchrella*. Its nonsynonymous-to-synonymous polymorphism ratio (*p*_N_/*p*_S_ = 0.066) was 14–16% higher than in *D. suzukii* (0.057–0.058), and its lineage-specific divergence ratio (*d*_N_/*d*_S_ = 0.229) was 13–18% higher than in *D. suzukii* (0.193–0.202; Fig. 3B). The same pattern was evident from nucleotide diversity: π_N_/π_S_ was 0.0785 (95% CI, 0.0754–0.0818) in *D. subpulchrella* and 0.0655–0.0680 in *D. suzukii*, a difference of 15–20%.

Positively selected orthologs overlapped more often than expected by chance. Among 8,554 orthologs tested in both species, 961 were significant on the *D. subpulchrella* lineage and 1,256 on the *D. suzukii* lineage; 347 were significant on both (Fig. 3C). This overlap was 2.46-fold greater than expected by random chance (hypergeometric P = 7.9 × 10^-71^). After matching genes for the number of informative sites - sites that contribute to an MK table (Pn, Ps, Dn, Ds) - the overlap remained 1.72-fold greater than expected (permutation P = 0.0005; 2,000 permutations). Repeating the analysis while including derived alleles at frequencies ≥5% rather than ≥15% produced the same pattern. Thus, our results support the conclusion that the same orthologs underwent independent adaptive protein evolution in both species more often than expected from shared statistical power alone.

### Functional enrichment of genes with significant MK tests

Initial analyses of the unpolarized candidate sets revealed both shared and species-specific patterns of functional enrichment (Table S10). Several terms concerned ciliary structures and motility, including axoneme (16 genes; fold enrichment = 4.34; Benjamini-adjusted P = 7.49 × 10^-4^), sperm flagellum (10 genes; fold enrichment = 6.67; adjusted P = 0.00131), cilium movement (10 genes; fold enrichment = 7.05; adjusted P = 0.00594), and cilium movement involved in cell motility (8 genes; fold enrichment = 8.11; adjusted P = 0.0100). Inner dynein arm and axonemal dynein complex were also enriched, as was transmembrane transport (48 genes; fold enrichment = 1.91; adjusted P = 0.0100). This pattern is consistent with rapid evolution of genes involved in sperm development and reproduction-related functions. The union of genes with significant MK tests across the four *D. suzukii* populations was enriched for general categories such as plasma membrane (403 genes; fold enrichment = 1.58; adjusted P = 5.88 × 10^-23^) and membrane (434 genes; fold enrichment = 1.33; adjusted P = 4.18 × 10^-10^), and genes related to transport, signaling, adhesion, midgut development, and olfactory functions. The genes with a significant MK test in all four *D. suzukii* populations were enriched for plasma membrane (193 genes; fold enrichment = 1.72; adjusted P = 5.79 × 10^-13^) and membrane (215 genes; fold enrichment = 1.50; adjusted P = 6.66 × 10^-9^). Terms related to olfaction included detection of chemical stimuli involved in the sensory perception of smell (18 genes; fold enrichment = 3.49; adjusted P = 0.00709), olfactory receptor activity (16 genes; fold enrichment = 3.46; adjusted P = 0.00711), and ionotropic olfactory receptor activity (14 genes; fold enrichment = 3.70; adjusted P = 0.00946). Terms related to ciliary motility and dynein function were also enriched, indicating an overlap in enriched functional categories between the two species, alongside terms associated with cell adhesion, epithelial integrity, midgut development, and membrane components (Table S10).

We used *D. melanogaster* FlyAtlas2 tissue-expression data as a proxy to estimate whether genes showing adaptive protein evolution show a tissue-biased pattern. *D. subpulchrella* genes with a significant MK test against *D. suzukii* were strongly enriched among genes with maximum expression in the male testis (229 genes; odds ratio = 2.46, P = 1.18 × 10^-23^, FDR = 3.91 × 10^-22^; Fig. S5d; Table S11). For the *D. suzukii*-focal analyses, the union of genes with significant MK tests was significantly enriched in the male midgut (85 genes; odds ratio = 1.77, P = 1.42 × 10^-5^, FDR = 4.69 × 10^-4^; Fig. S5e). For genes with a significant MK test in all four populations (common4 set), the strongest signals were observed for male crop (29 genes; odds ratio = 1.82, P = 0.00357, FDR = 0.0729) and male testis (177 genes; odds ratio = 1.27, P = 0.00442, FDR = 0.0729), although neither passed the FDR threshold (Fig. S5f; Table S11).

The lineage-specific analyses identified two functional patterns. First, chemosensory genes (odorant, gustatory and ionotropic receptors, odorant-binding proteins, pickpocket channels and other genes annotated to sensory perception of chemical stimuli; 233 genes) carried more nonsynonymous fixed differences on the *D. suzukii* lineage than expected from the genome-wide ratio between the two lineages (23% more; P = 0.005 against 10,000 random gene sets matched on chromosome arm and number of informative sites), whereas synonymous fixed differences and polymorphism did not differ from the genome (P = 0.59 and 0.19; Fig. 3D). The proportion of adaptive amino-acid substitutions in these genes was 0.76 on the *D. suzukii* lineage and 0.68 on the *D. subpulchrella* lineage (difference 0.083; 95% CI 0.039–0.132). About 60% of the excess was in ionotropic receptor genes of the Ir7, Ir52, Ir60 and Ir94 groups, which in *D. melanogaster* are expressed in gustatory neurons; odorant receptor genes contributed almost none. Second, genes with maximal expression in the testis were enriched among genes with a significant MK test on both lineages, more strongly on the *D. subpulchrella* lineage (power-matched fold enrichment = 1.56; FDR = 2.1 × 10^-16^) than on the *D. suzukii* lineage (1.20; FDR = 0.0047; odds ratio for genes significant on only one lineage = 1.54; BH-adjusted P = 0.022). This contrast came from polymorphism, not from divergence: the ratio of *D*n/*D*s between the lineages in testis-maximal genes equaled the genome value (0.98; 95% CI 0.93–1.03), whereas nonsynonymous polymorphism in these genes was relatively higher in all four *D. suzukii* populations. Among individual genes, the strongest *D. subpulchrella*-lineage candidates included *uncoordinated*, *Dynein intermediate chain at 61B*, *meiotic P26* and *cal1*, and the strongest *D. suzukii*-lineage candidates included *bric à brac 2*, *Chitinase 5*, *Aldehyde oxidase 3* and *Otopetrin-like b* (Supplementary Data 2). These genes are therefore promising candidates for further investigation.

At the individual-gene level, polarized MK tests detected both shared and lineage-specific signals of adaptive evolution in chemosensory and mechanosensory genes. For example, *Or98a*, *Gr23a*, *Ir52a*, *Trpgamma*, and *ppk10* met the significance criterion in *D. subpulchrella* and all four *D. suzukii* populations. In contrast, *Gr93a*, *Ir94f*, and *ppk15* met the criterion in all four *D. suzukii* populations but not in *D. subpulchrella*, whereas *Gr43a* and *Tmem63* showed signals in *D. subpulchrella* (Fig. 3E).

### Recurrence of adaptive-evolution candidates across *Drosophila* lineages

Genes identified as having a significant MK test in the present study overlapped significantly with previously reported targets of adaptive protein evolution. Of the 638 genes reported by Zhao and Begun (2017) for the *D. melanogaster*–*D. simulans* comparison, 601 had pair-wise orthologs and enough variable sites to be tested in the *D. subpulchrella*–*D. suzukii* analysis, and 93 of which had a significant MK test in the *D. subpulchrella* sample (Fig. 3F). This overlap was 2.66-fold greater than expected from the genome-wide frequency of genes with a significant MK test (one-sided Fisher’s exact test, BH-adjusted P = 4.30 × 10^-18^), suggesting recurrent adaptive protein evolution in *Drosophila* lineages.

The same pattern was found in each *D. suzukii* population. Among the four *D. suzukii* populations, 596–598 of the Zhao and Begun genes were testable, of which 124 had a significant MK test in Kan, 146 in Sap, 133 in Sap2, and 145 in Tok (Fig. 3F). These values corresponded to 20.8–24.4% of the testable reference genes and represented 1.93- to 2.15-fold enrichment over the corresponding genome-wide expectations. Enrichment was significant in all four populations (BH-adjusted P ≤ 2.72 × 10^-13^).

The enrichment was stronger for the more restricted set of 66 genes reported by Zhao and Begun to show evidence of adaptive evolution in both the *D. melanogaster*–*D. simulans* and *D. hydei*–*D. mojavensis* comparisons. Sixty-four of these genes were testable in each focal analysis. Twenty had a significant MK test in the *D. subpulchrella* sample, whereas 24–26 had a significant MK test in each *D. suzukii* population (Fig. 3G). The observed overlaps were 3.11- to 5.37-fold greater than expected, and all were significant after correction for multiple testing (BH-adjusted P ≤ 1.54 × 10^-7^). Because genes in the 638-gene set contained more informative sites (sites with larger Pn + Ps + Dn + Ds) than other genes (median, 78–85 versus 60–64), we recalculated the expected overlaps while holding the number of genes with significant MK tests constant within deciles of informative-site number (Methods). All ten overlaps remained significant (largest BH-adjusted P = 0.0015), with power-matched fold enrichments of 1.52–2.08 for the 638-gene set and 1.75–2.94 for the 66-gene set (Table S12). Together with the excess overlap between the *D. subpulchrella* and *D. suzukii* lineages, these results indicate that a shared subset of genes repeatedly undergoes adaptive protein evolution across divergent *Drosophila* lineages.

### Transposable elements in the reference genomes and pooled samples

The genomes of *D. suzukii*, *D. subpulchrella*, and *D. biarmipes* are markedly larger than that of *D. melanogaster*, raising the possibility that transposable element (TE) accumulation contributed to their increased genome sizes. To test this hypothesis, we identified and classified TEs in each genome and compared their abundance, composition, and genomic contribution between the two species. To quantify the genomic contribution of TEs, we annotated TE-derived sequences using RepeatMasker with the complete DSu-TE library (Mérel et al. 2021). These sequences covered 46.4% of the *D. subpulchrella* reference assembly and 50.1% of the *D. suzukii* assembly (Fig. 4A). LTR elements accounted for the largest annotated fraction in both assemblies, covering 18.3% and 20.8% of the respective genomes. LINE, rolling-circle, and DNA elements each covered smaller fractions. Among the ten TE groups with the most RepeatMasker alignment rows in *D. subpulchrella*, RC/Helitron and LTR/Gypsy ranked highest in both assemblies (Fig. 4B).

**Figure 4.**
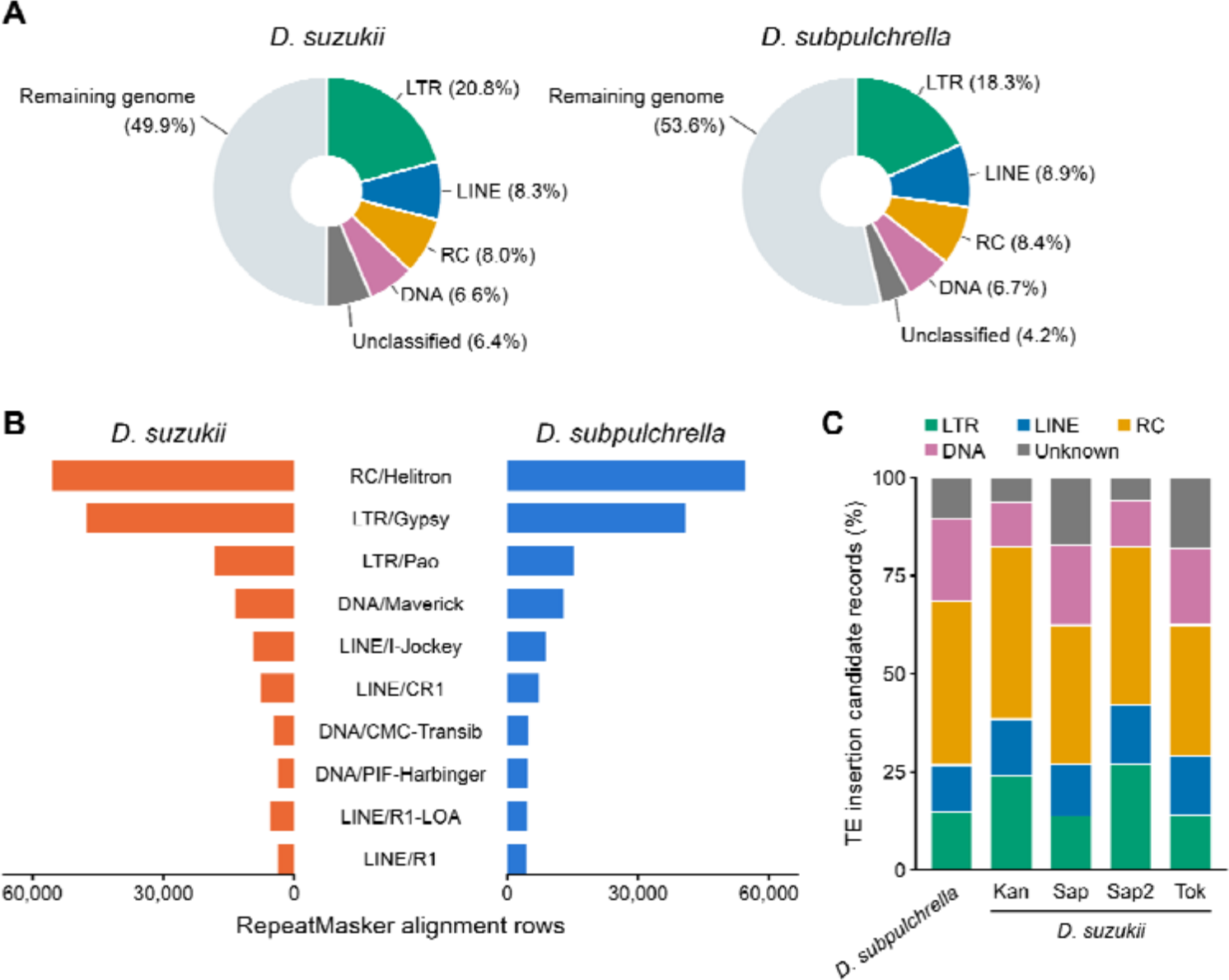
Transposable elements in the reference genomes and pooled samples of *D. suzukii* and *D. subpulchrella*. (A) Fractions of each reference assembly annotated by RepeatMasker using the complete DSu-TE library (Mérel et al. 2021). Remaining genome denotes bases not annotated with this library. (B) Numbers of RepeatMasker alignment rows for the ten TE groups with the most hits in *D. subpulchrella*. Orange denotes *D. suzukii* and blue denotes *D. subpulchrella*. An alignment row does not necessarily represent a distinct TE copy or insertion. (C) TE-order composition of positive-frequency insertion candidate records detected by PoPoolationTE2 in each pooled sample. Bars show percentages of filtered candidate records, including paired forward–reverse and single-sided signatures. Thus, panel A summarizes genomic coverage in bases, whereas panel C summarizes candidate-record counts. LTR, long terminal repeat; LINE, long interspersed nuclear element; RC, rolling-circle element; DNA, DNA transposon.

To detect TE insertions and estimate their frequencies in the pooled samples, we analyzed paired-end sequencing reads using PoPoolationTE2. The filtered output contained 56,516 TE-insertion candidate records for *D. subpulchrella* and 17,063–73,299 records per *D. suzukii* population. Rolling-circle elements formed the largest share of candidate records in every sample (33.3–43.8%; Fig. 4C). The proportion classified as LTR was higher in Kan and Sap2 (24.1% and 27.0%) than in the other three samples (13.7–14.8%). The estimated-frequency distributions also differed among samples (Fig. S6). Candidate records with frequencies below 0.10 accounted for approximately 90% of the filtered records in Kan and Sap2, compared with 41.6% in the *D. subpulchrella* sample, 64.8% in Sap, and 54.0% in Tok. Kan and Sap2 were also the two libraries with many read pairs in which both reads map to the same strand (12.5% and 4.1% of pairs, compared with at most 0.25% in the other samples). Because PoPoolationTE2 uses read-pair orientation to detect insertions, this library artifact may contribute to the excess of low-frequency records in these two samples. Conversely, records with estimated frequencies of at least 0.90 comprised 9.8%, 15.7%, and 21.0% in *D. subpulchrella*, Sap, and Tok, respectively, but only 2.2% in Kan and 3.7% in Sap2. Overall, our analyses show a clear pattern of TE enrichment in the suzukii species complex, which contributes to large genome sizes. However, population frequencies of TEs need to be investigated in the future.

### Gene duplication in D. suzukii and D. subpulchrella

Gene duplication can generate novel functions (Long et al. 2013). Annotation-based counts substantially overestimated copy-number divergence between *D. subpulchrella* and *D. suzukii*. We therefore inferred copy number from genomic loci, corrected these estimates using population read depth, and required agreement across assemblies and samples. We identified 175 high-confidence changes: 172 copy-number differences and three pseudogenizations (Supplementary Data 3). Of these, 63 gains and two pseudogenizations occurred on the *D. subpulchrella* lineage; 41 gains and 17 losses on the *D. suzukii* lineage; and 31 gains, eight losses, and one pseudogenization on their shared branch after divergence from *D. biarmipes*. Twelve differences could not be polarized because *D. biarmipes* differed from both focal species. Most changes involved a single copy (145 of 172), indicating that gene content is largely conserved despite the difference in genome size.

Of 135 gains, 55 were tandem duplications, 36 dispersed DNA-based duplications, and 20 retropositions; 12 involved multiple mechanisms, and 12 were ambiguous or on unplaced scaffolds. The two *D. suzukii* assemblies agreed on the origin of 39 of 41 lineage-specific gains, and the focal species agreed on the origin of 30 of 31 shared gains. Immunity was the only prespecified category enriched for copy-number changes. Changes affected 12 of 222 immunity-related paralog groups and 160 of 11,055 other groups after stratification by family size (Mantel–Haenszel odds ratio = 2.77, P = 0.0017, FDR = 0.028). They included a tandem gain in the *Attacin* antimicrobial-peptide cluster on the shared branch and *D. suzukii* losses of one copy from each of the *lectin-37Db*, scavenger-receptor *Sr-C*, and transglutaminase groups. Chiu et al. 2013 (Chiu et al. 2013) also identified immunity genes among families expanded or contracted in *D. suzukii*.

Only four high-confidence changes in the prespecified chemosensory and detoxification families occurred on the *D. suzukii* lineage: a tandem duplication of *Or19* (copies 2.4 kb apart on the X chromosome; (Ramasamy et al. 2016)), a fifth, disrupted *Or67a* locus (Hickner et al. 2016; Ramasamy et al. 2016), loss of one of two *Gr92a* copies, and an additional α-esterase locus. Several receptor expansions described as *D. suzukii*-specific probably began earlier (Ramasamy et al. 2016). *Or23a* and *Gr59a* had intermediate copy numbers in *D. subpulchrella*, consistent with expansion before the species split and a subsequent gain in *D. suzukii*. These patterns did not meet our high-confidence criteria because they relied on a single *D. subpulchrella* assembly. Hickner et al. (Hickner et al. 2016) found five *Or23a* copies in *D. takahashii* and one in *D. biarmipes* and inferred losses in *D. biarmipes* from a larger ancestral set, supporting an expansion before *D. suzukii* diverged from *D. subpulchrella*. Crava et al. 2020 (Crava et al. 2020) found *Gr59a* copies shared by *D. suzukii* and *D. biarmipes* and one copy unique to *D. suzukii*, also supporting an early expansion followed by a later gain. The orthologous *Or74a* locus, previously reported as a pseudogene in *D. suzukii* (Hickner et al. 2016; Ramasamy et al. 2016), is truncated in both focal species, suggesting that its initial disruption preceded their divergence. Thus, copy-number evolution produced a small, targeted set of changes rather than broad expansions of sensory or detoxification families associated with oviposition in ripening fruit.

Chiu et al. 2013 (Chiu et al. 2013) reported seven *D. suzukii*-specific retrogenes derived from *RpS14a*, *Sce*, *T-cp1*, β*Tub97EF* (two copies), *RpL36*, and *VhaAC39*, all with complete open reading frames in the WT3 strain. We found intronless copies of four of the six parental genes (*RpL36*, *RpS14*, *T-cp1*, and *VhaAC39-1*) in IsoJpt1.0 and both WT3 assemblies (Chiu et al. 2013; Paris et al. 2020), but not in *D. subpulchrella* or *D. biarmipes*, supporting their classification as species-specific retrocopies.

The most notable change in a cuticle-related family occurred on the shared branch. *yellow-d* expanded from one copy in *D. melanogaster* and *D. biarmipes* to four copies in both focal species, as supported by read depth and both *D. suzukii* assemblies. In *D. suzukii*, the four copies form a tandem array. In *D. subpulchrella*, three are tandem and the fourth lies about 240 kb away in the opposite orientation; the two ends coincide with the breakpoints of the polymorphic 2R inversion. Ectopic recombination between *yellow-d* copies may have generated the inversion, or the inversion may have separated one copy from an ancestral array. Yellow-family proteins contribute to cuticle pigmentation and sclerotization. Because the expansion predates the species split, it coincides with the origin of the enlarged, sclerotized ovipositor shared by both species rather than with the invasive ecology of *D. suzukii*. Expression and functional data are needed to test this association.

The only high-confidence change in a major mechanosensory channel was a *D. subpulchrella*-specific duplication of *inactive* (*iav*), a TRPV channel expressed in chordotonal neurons. The new copy lies about 77 kb from its parent on the X chromosome in the opposite orientation. The two intact proteins are 99.8% identical across 1,117 amino acids, and each locus has single-copy read depth in the population pool and reference strain. Recent work suggests that knocking out *iav* in *D. melanogaster* affects egg-laying behavior (He et al. 2026), but whether the duplication affects sensory or oviposition biology remains unknown.

## Discussion

The divergence time between *D. suzukii* and *D. subpulchrella* is similar to that between the classic sister-species pair *D. melanogaster* and *D. simulans* (Fig. 1a; (Garrigan et al. 2012; Durkin et al. 2021)). Reproductive isolation between *D. suzukii* and *D. subpulchrella* remains incomplete: laboratory crosses between newly eclosed *D. subpulchrella* females and *D. suzukii* males produced small numbers of offspring, including fertile female hybrids (Muto et al. 2018). This partial compatibility resembles that between *D. simulans* and *D. mauritiana*, which produce fertile female hybrids but generally sterile male hybrids (Meiklejohn et al. 2013). Moreover, *D. biarmipes* diverged from the two focal species at approximately the same evolutionary depth that separates *D. yakuba* from the *D. melanogaster–D. simulans* lineage. Together, these three species could provide a complementary comparative system for studying genome evolution, adaptation, and reproductive isolation. The unusually low mitochondrial divergence is consistent with introgression after the species split, but comparison with X-linked divergence and data from reciprocal hybrid crosses will be needed to distinguish introgression from retained ancestral polymorphism.

Sister species that differ in ecological success provide a direct way to ask how the genome of an invasive species differs from that of non-invasive relatives. *D. suzukii* and *D. subpulchrella* share the derived ovipositor morphology that allows oviposition in ripening fruit, yet only *D. suzukii* has become a global pest. We compared the two species using pooled population samples from Japan, which is part of the native range of both species, and used a new near-chromosome-level assembly of *D. biarmipes* as an outgroup to assign substitutions to each lineage. We report three main results. First, *D. subpulchrella* has a smaller long-term effective population size than the Japanese populations of *D. suzukii*. Second, purifying selection on amino-acid mutations is less efficient in *D. subpulchrella*, whereas adaptive protein evolution is extensive on both lineages and the proportion of adaptive amino-acid substitutions is similar once polymorphisms shared between the species are not counted as substitutions. Third, genes with signals of adaptive protein evolution in these two species overlap more than expected with genes that show adaptive protein evolution in other *Drosophila* lineages; these proteins are likely associated primarily with rapidly evolving reproductive genes, but may not be directly associated with the species’ invasiveness. The clearest *D. suzukii*-specific signal instead lies in chemosensory genes: excess nonsynonymous substitutions, driven mainly by gustatory ionotropic-receptor groups, identify taste and substrate-choice pathways as candidates for the gradual ecological divergence of *D. suzukii*.

The smaller long-term effective population size of *D. subpulchrella* does not depend on the method of estimation. *D. subpulchrella* had the lowest estimate with short-intron and four-fold sites, with Watterson’s θ and with π, and after all samples were subsampled to the same read depth; across these analyses, its estimate was lower than that of each *D. suzukii* population. Two further observations support this result. First, the *D. subpulchrella* pool combines strains from several localities and years; differentiation among localities increases the diversity of a combined sample relative to that of a single local population, so the difference is conservative. Second, genome-wide window means of π are similar in the two species, but this similarity is a consequence of genome composition: about 30 Mb of gene-poor, low-diversity sequence is analyzed in the *D. suzukii* assembly but is largely absent from the *D. subpulchrella* assembly. Divergence from *D. biarmipes* was only 3–5% lower in *D. subpulchrella* and did not differ among chromosome arms.

Diversity-based estimates of effective population size integrate population history over millions of generations. The difference we observe therefore describes the long-term history of the two lineages, not their present census sizes. A smaller long-term population of *D. subpulchrella* is consistent with its more restricted geographic distribution and with its weaker preference for ripening fruit (Durkin et al. 2021), both of which may limit the habitats and resources available to it. For *D. suzukii*, a large native population implies a large pool of standing genetic variation. The diversity we observe at four-fold sites is similar to that reported for other native-range *D. suzukii* populations (Feng et al. 2024). Genetic variation in source populations is thought to contribute to the success of introduced populations (Dlugosch and Parker 2008), but whether the large native population of *D. suzukii* contributed to its invasion cannot be tested with native-range samples alone.

Our analysis of adaptive protein evolution focused on amino-acid substitutions assigned to the *D. suzukii* and *D. subpulchrella* lineages over the 2–3 million years since their divergence, a period that largely predates the recent worldwide spread of *D. suzukii*. They therefore describe the long-term evolution of each lineage, including the period in which traits associated with the use of ripening fruit evolved, rather than adaptation during the invasion. Over this period, we found no evidence that the *D. suzukii* lineage had an unusually high proportion of adaptive substitutions: its α (0.70–0.71) did not differ from that of its sister lineage (0.71).

Genes showing adaptive protein evolution in *D. subpulchrella* and *D. suzukii* were also enriched among previously identified targets in other *Drosophila* lineages. After matching genes by the number of informative sites to account for differences in statistical power, enrichment was 1.52– 2.08-fold for genes identified in the *D. melanogaster–D. simulans* comparison and 1.75–2.94-fold for genes identified in both that comparison and the *D. hydei–D. mojavensis* comparison (Zhao and Begun 2017). Within the *suzukii* subgroup, 347 genes showed lineage-specific adaptive signals in both *D. subpulchrella* and *D. suzukii*, 1.7-fold more than expected after matching. These overlaps support the idea that a subset of genes repeatedly undergoes adaptive protein evolution across *Drosophila*, as expected for genes involved in continually changing processes such as reproduction and immunity (Swanson and Vacquier 2002; Obbard et al. 2009), but may not be specifically associated with invasion.

The clearest lineage-specific signal involved chemosensory genes, which had 23% more nonsynonymous fixed differences on the *D. suzukii* lineage than expected from the genome-wide pattern. This excess was not accompanied by greater synonymous divergence or nonsynonymous polymorphism, making positive selection more likely than ongoing relaxation of constraint, although an earlier period of relaxed constraint cannot be excluded. The signal arose primarily from ionotropic receptors associated with gustatory neurons, whereas odorant receptors contributed little. This pattern is consistent with the importance of taste and oviposition behavior in the gradual ecological shift of *D. suzukii* (Keesey, Knaden, and Hansson 2015; Karageorgi et al. 2017; Durkin et al. 2021; Dweck et al. 2021). However, we combined the chemosensory category after individual receptor families were examined, so this result should be interpreted in this context. The individual family (Or, Gr, Ir, or Obp) did not differ significantly between lineages after Benjamini–Hochberg correction across the four family-level tests, due to smaller gene numbers in each category.

Differentiation among the four Japanese *D. suzukii* populations was low (mean autosomal *F*_ST_ < 0.02), consistent with substantial gene flow across the native range. Differentiation was consistently higher on the X chromosome, as expected from its smaller effective population size. Several highly differentiated regions were repeat-rich or gene-poor and may reflect poor mappability or collapsed paralogs rather than local adaptation. Similarly, although the two genome assemblies contained comparable proportions and classes of transposable elements, technical differences among sequencing libraries prevented us from interpreting variation in TE-frequency spectra as evidence of differences in TE activity.

Our conclusions are subject to several intended limitations. *D. subpulchrella* is represented by a composite pool of Japanese strains, so differences between the species are partly confounded with differences in sampling design, and population structure within *D. subpulchrella* could not be assessed. In addition, pooled sequencing estimates allele frequencies but not haplotypes, which limits demographic inference; however, demographic inference was not the focus of this study. Finally, all *D. suzukii* samples came from the native range, so our results do not address diversity in invasive populations, as previous work has already demonstrated (Adrion et al. 2014; Lewald et al. 2021). This was by design: the aim of this work was to compare native-range genetic diversity between the two species and to provide insight into how their histories may have contributed to their differing ability to spread to other parts of the world.

Overall, *D. suzukii* and *D. subpulchrella* differ in long-term effective population size and the efficacy of purifying selection but have similar genome-wide proportions of adaptive amino-acid substitutions. We also identified inversions in *D. subpulchrella* that should be considered in future experimental-evolution and population-genomic studies. Together with evidence of mitochondrial introgression, these findings and the genomic resources developed here provide a comparative framework for investigating the evolutionary changes associated with the ecological divergence of *D. suzukii*.

## Materials and methods

### Genome sequencing and assembly

*D. biarmipes* genomic DNA was extracted from one adult female of the inbred strain raj3* (Chen et al. 2014). A size-selected PacBio HiFi library was prepared and sequenced on a PacBio Sequel II instrument at The Rockefeller University. Sequencing produced 543,103 HiFi reads (9.44 Gb; mean read length 17.4 kb), which corresponds to approximately 49-fold coverage of the final assembly. The reads were assembled with hifiasm v0.16.0 (Cheng et al. 2021) with default parameters. Contigs were assigned to chromosome arms X, 2L, 2R, 3L, 3R and 4 using blastp and later confirmed using chromosome synteny analyses. The final assembly, RU_DBia_V1.1 (BioProject PRJNA858076; GenBank GCA_025231255.1; RefSeq GCF_025231255.1), is 193.6 Mb long and contains 51 sequences without gaps: six chromosome-scale sequences and 45 unplaced sequences (contig N50 = 26.9 Mb; L50 = 4; GC content 41.5%). Genes were annotated by the NCBI Eukaryotic Genome Annotation Pipeline (*D. biarmipes* Annotation Release 103). To support annotation, we also sequenced RNA from mixed age of adult testis, adult ovary, larvae and pupae of the same strain (Illumina NovaSeq 6000).

*D. suzukii* was sequenced similarly from multiple females from a line derived from the WT3 strain (Chiu et al. 2013) after 10 generations of inbreeding. The final assembly, Dsuz_RU_1.0 (BioProject PRJNA1061220; GenBank GCA_037355615.1; RefSeq GCF_037355615.1), is 178.7 Mb long and contains 28 gapless sequences, including six chromosome-scale sequences (contig N50 = 26.7 Mb; L50 = 4; GC content 40.5%). The GenBank version also contains the mitochondrial genome, which is not part of the RefSeq version. Genes were annotated by NCBI (annotation GCF_037355615.1-RS_2024_06).

### Fly strains and population sampling

We generated population genomic data for *D. subpulchrella* using iso-female strains collected in Japan. Of these, 43 were collected in Narusawa, Yamanashi (4 in 2016, 1 in 2019, 2 in 2021, and 36 in 2023). The remaining four were collected in Shiga-kogen, Nagano (2 in 2003), Matsumoto, Nagano (1 in 1982), and Hiratsuka, Kanagawa (1 in 1979). One 7–14-day-old female was used from each strain. Because only females were included, both the autosomal and X-linked haploid sample sizes were 94. Strain-level metadata, including strain name, collection locality, collection date, and collector, are provided in Table S2 and Fig. 2A. Although many strains were collected from Narusawa Village, Yamanashi Prefecture, Japan, the pooled sample should not be interpreted as representing a single local population. Rather, it represents a composite sample of Japanese *D. subpulchrella* iso-female strains collected across multiple localities and years.

For comparative analyses, we used four Japanese *D. suzukii* Pool-seq datasets: Kanazawa (JP-Kan) and a second Sapporo sample (JP-Sap2), first reported by (Feng et al. 2024), and Sapporo (JP-Sap) and Tokyo (JP-Tok), reported by (Olazcuaga et al. 2020). Hereafter, we omit the “JP-” prefix and refer to these populations as Kan, Sap, Sap2, and Tok. Their autosomal haploid sample sizes were 424, 100, 302, and 100, respectively (Table S3).

### Other reference genomes

Population genomic analyses of *D. suzukii* were performed using the near-chromosome-level CBGP_Dsuzu_IsoJpt1.0 reference assembly (NCBI RefSeq accession GCF_043229965.1). Analyses of *D. subpulchrella* were performed using the RU_Dsub_v1.1 reference assembly (NCBI RefSeq accession GCF_014743375.2). Reference genome annotations in GFF3 format corresponding to these assemblies were used for analyses requiring gene and coding-sequence coordinates.

### Genome synteny analysis

Chromosome-scale synteny was examined among *D. suzukii*, *D. subpulchrella*, *D. biarmipes*, and *D. melanogaster*. Before alignment, all four genome assemblies were hard-masked using RepeatMasker v4.2.2 with Dfam 3.9, the *Drosophila* search taxon (-species 7215), the RMBlast search engine, and default sensitivity. Protein-level whole-genome alignments were generated for adjacent species in the phylogenetic series (*D. suzukii*–*D. subpulchrella*, *D. subpulchrella*–*D. biarmipes*, and *D. biarmipes*–*D. melanogaster*) using PROmer from MUMmer v4.0.1 in mumreference anchoring mode. One-to-one alignments of at least 100 bp were extracted using delta-filter −1 −l 100, and alignment coordinates were obtained using show-coords. For downstream analyses and visualization, alignment blocks were retained if they spanned at least 500 bp on both the reference and query sequences and had at least 50% amino-acid identity between the translated sequences.

These filters retained 77,307 *D. suzukii*–*D. subpulchrella*, 45,151 *D. subpulchrella*–*D. biarmipes*, and 26,249 *D. biarmipes*–*D. melanogaster* blocks (median, 708–750 bp). Within homologous chromosomes, consecutive collinear blocks were joined when orientation was constant, backward query steps were at most 20 kb, and gaps were at most 100 kb. Segments shorter than 50 kb or containing fewer than three blocks were removed; remaining segments were rejoined across gaps up to 500 kb. Breakpoint densities used segment length, and a 200-kb minimum segment threshold yielded 42, 61, and 141 breakpoints, respectively. *D. suzukii*–*D. subpulchrella* breakpoints were assigned by parsimony: proximity within 100 kb to a *D. subpulchrella*–*D. biarmipes* breakpoint supported the *D. subpulchrella* lineage, whereas location at least 100 kb inside a conserved segment supported *D. suzukii*. We compared lineage counts with a two-sided binomial test. Unmasked *D. suzukii* chromosome 3 was also aligned to Dsuz_RU_1.0 and RU_Dsub_v1.1 with minimap2 v2.30 (-x asm20; primary mapping quality ≥20).

Chromosome correspondences were assigned from retained one-to-one sequences. For display, *D. subpulchrella* was oriented to *D. suzukii*, *D. biarmipes* to *D. subpulchrella*, and *D. melanogaster* to *D. biarmipes*, choosing orientations that maximized broad-scale collinearity. These display choices do not identify ancestral orientation or assign rearrangements to a lineage. We merged overlapping blocks with BEDTools v2.31.1, calculated unique aligned bases as a fraction of assembly length, and drew chromosome-scale synteny diagrams in R.

### Population genome sequencing of *D. subpulchrella*

Whole bodies from 47 *D. subpulchrella* females were pooled before phenol–chloroform DNA extraction. Briefly, the pooled flies were homogenized in an extraction buffer containing 0.1 M Tris-HCl (pH 9.0), 0.1 M EDTA, and 1% SDS. The homogenate was incubated at 70°C for 30 min, followed by protein precipitation with 8 M potassium acetate. After centrifugation, the supernatant was subjected to two rounds of phenol–chloroform extraction. Genomic DNA was precipitated with isopropanol, washed with 70% ethanol, air-dried, and resuspended in distilled water. DNA quality and quantity were assessed using a TapeStation before the pooled genomic DNA was subjected to Illumina paired-end sequencing.

### Read alignment and coverage filtering

Trimmomatic v0.36-trimmed reads were aligned to RU_Dsub_v1.1 (*D. subpulchrella*) or IsoJpt1.0 (*D. suzukii*) with BWA-MEM v0.7.19, respectively. Coordinate-sorted initial BAMs were used for MK variant calling. For diversity, *F*_ST_, and effective-population-size analyses, alignments were name-sorted, processed with samtools fixmate, coordinate-sorted, and deduplicated with markdup -r. We retained properly paired primary alignments with mapping and base qualities ≥20 and analyzed autosomes and X chromosomes separately. For diversity, *F*_ST_, and effective-population-size analyses, depth limits were the greater of 10 reads or the covered-site fifth percentile and the 98th percentile. We masked RepeatMasker intervals and an indel plus five flanking bases when an indel had at least three supporting reads and 5% of local usable depth. These filters were not applied to the initial BAMs used for MK calling.

### Population genomic summary statistics

Pool-seq statistics were calculated with grenedalf v0.6.3 (Czech, Spence, and Expósito-Alonso 2024) for the four *D. suzukii* populations and the *D. subpulchrella* pool, using species-specific references and pool chromosome counts. Analyses included the autosomes and X chromosome but excluded Y-linked and unplaced sequences. To detect cross-species sample contamination, we estimated cross-species DNA contributions at coding sites where one species carried a derived allele relative to *D. biarmipes*, correcting for sequencing error and bootstrapping 1-Mb blocks for confidence intervals. Mitochondrial contributions were estimated at diagnostic sites against the *D. suzukii* mitochondrial reference. We then estimated π, θ_W_, and Tajima’s *D* in nonoverlapping 20-kb windows, requiring a minimum allele count of two and applying the depth, indel, and repeat filters above. Valid-locus averaging was used; windows without finite estimates were missing, and summary means were unweighted across windows with at least one passed polymorphic site. For visualization, centered rolling means spanned 25 windows (nominally 500 kb) within each chromosome or scaffold, allowed partial terminal windows, and omitted missing values. Four-population *D. suzukii* means used windows that are finite in all populations; all finite raw-window estimates remain plotted.

### Depth standardization

At valid sites we sampled without replacement to 30 autosomal or 25 X-linked reads, retaining 91–99% and 87–98% of valid sites, respectively. We recalculated π, θ_W_, Tajima’s *D*, and *N*_e_ from these counts and obtained confidence intervals from 2,000 bootstrap replicates.

Per-site counts came from duplicate-removed BAMs using SAMtools mpileup v1.9 with mapping and base qualities ≥20, properly paired reads, and base-alignment quality disabled. We applied the depth and indel filters above, excluded sites above the 99th depth percentile, required a minimum allele count of two, and used Pool-seq estimators from (Kofler et al. 2011). Short-intron sites were positions 8–30 of introns 40–65 bp long. Estimates were 2–3% below the corresponding grenedalf values.

### Pairwise population differentiation

Pairwise *F*_ST_ among *D. suzukii* populations was estimated with grenedalf v0.6.3 from a four-sample sync file. RepeatMasker sites were removed, and sample-specific depth and indel exclusions were treated as missing. We used the Pool-seq-corrected unbiased Hudson estimator, minimum allele count two per sample, minimum total SNP frequency 0.01, and nonoverlapping 20-kb windows; finite negative estimates were retained.

Population branch lengths were calculated from 7,813 windows with finite *F*_ST_ for all six pairs and passed-site counts above each pair’s 10th percentile. For population P, branch length was the mean of (*FPQ* + *FPR* − *FQR*)/2 over pairs Q and R. The X-to-autosome ratio of excess Sap branch length was bootstrapped over 1-Mb blocks (2,000 replicates; 146 autosomal and 33 X-linked blocks).

### Effective population size estimation

We estimated diversity-based *N*_e_ from short-intron and fourfold-degenerate sites using the filtered BAMs, pool sizes, P98 depth limits, and indel and repeat masks above. Short-intron sites were positions 8–30 of 40–65-bp introns, excluding overlaps with exons. Fourfold sites were third positions of CCN, ACN, GTN, GCN, and GGN codons in the longest valid complete transcript per gene; conflicting coding interpretations were excluded. For each neutral site class, grenedalf estimated θ_W_ in nonoverlapping 20-kb windows with minimum allele count two and mapping and base qualities ≥20. Callable-site-weighted means included invariant and passed polymorphic loci.

Autosomal and X-linked *N*_e_ were θ_W_/(4μ) and θ_W_,X/(3μ), respectively, assuming equal sex ratio. The primary mutation rate was 3.3 × 10^-9^ per site per generation; sensitivity rates were 2.8 × 10^-9^ and 5.49 × 10^-9^. Ninety-five percent confidence intervals came from 10,000 chromosome-stratified bootstrap replicates of 1-Mb blocks and exclude mutation-rate uncertainty.

### Detection of polymorphic inversions

Illumina reads from the *D. subpulchrella* reference strain used to assemble RU_Dsub_v1.1 (SRR12476582; inbred strain Dsub33 F10 #4) served as a negative control. A random 35% of read pairs (104.6 million reads; seqtk v1.4) was aligned to RU_Dsub_v1.1 with BWA-MEM v0.7.18. Reads were sorted and duplicates marked with SAMtools v1.21; 96.6% mapped and 2.7% were duplicates. Inversions were called separately in duplicate-removed pool and reference-strain alignments using Delly v1.7.3 (delly call -t INV; minimum paired-end mapping quality 20). Call sets were merged with site filters disabled, using a maximum breakpoint offset of 1 kb and reciprocal overlap of at least 0.8, and genotyped in both alignments. Junction frequency was estimated separately from discordant read pairs and split reads as supporting reads divided by supporting plus reference reads.

Initial candidates were at least 10 kb long, had at least four supporting reads and a pool frequency of at least 0.05, and had at least 10 informative reference-strain reads, no more than one of which supported the junction. Complementary junctions were paired when both endpoints were within 5 kb. Candidates retained for validation were at least 100 kb long, had both junctions and at least 10 supporting read pairs across them, and contained less than 50% repetitive sequence within 1 kb of each breakpoint. Independent validation used one-to-one PROmer alignment blocks grouped into collinear segments. An inversion was validated when both endpoints were within 20 kb of segment boundaries in the *D. suzukii* and *D. biarmipes* comparisons and reversing the segment restored chromosome, orientation, and endpoint collinearity with both species. SNP-frequency differentiation was evaluated within each inversion and within 200 kb of each breakpoint by comparison with 1,000 length-matched intervals on the same chromosome.

### Allele-frequency scan for inversions

Sites within sample-specific depth limits and outside indel and RepeatMasker masks were retained. Alleles required at least three reads and representation on both strands; sites with MAF at least 0.05 were classified as SNPs. In each 100-kb window with at least 50 SNPs, SNPs were counted in 18 MAF bins of width 0.025. Expected counts were derived from the chromosome-class spectrum after fitting a window-specific log-linear MAF trend with a Poisson generalized linear model. For each pair of adjacent bins, enrichment was scored as z = (observed - expected)/sqrt(expected); windows with maximum z at least 4 were considered strong. A run comprised at least three consecutive strong windows with peak frequencies within 0.05, and a cluster comprised at least four strong windows within 1 Mb with peak frequencies within 0.025. Significance was assessed by 1,000 within-chromosome permutations. The dot chromosome, the gene-poor center of *D. suzukii* chromosome 3 (27–62 Mb), and clusters at MAF at least 0.40 were excluded from candidate interpretation. Sensitivity was assessed by adding simulated arrangement-specific SNPs to 1-Mb blocks in the observed *D. subpulchrella* data across arrangement frequencies of 0.1–0.5 and a range of divergences.

### Selective-sweep scans

Selective-sweep scans used the depth and mask filters above on major chromosomes. Alleles required three reads, support on both strands, and at least 1% of site depth. We sampled 20 reads per qualifying site and ran SweepFinder2 v1.0 on a 2-kb grid in 1-Mb sections with 100-kb flanks, using sample- and chromosome-class-specific folded spectra.

Constant-size and two-epoch models were fitted to each folded 20-read spectrum with moments v1.6.1. The two-epoch model fitted all frequency classes within 3.6% and calibrated 40 msprime v1.4.4 simulations of 1.2-Mb segments per sample and chromosome class (ancestral size, 10,000 diploids; recombination-to-mutation ratio, 2). Simulations reproduced pool sampling, empirical depth, strand filters, and 20-read subsampling; the central 1 Mb was scanned with SweepFinder2.

Peaks were contiguous grid points above the selected CLR threshold and were merged across gaps below 10 kb. Among the 0.99, 0.999, and 0.9999 simulated quantiles and the simulated maximum, we reported the lowest threshold with estimated FDR ≤0.10. Chromosome 4 was excluded because its low recombination was absent from the null model.

Sweep-associated RefSeq mRNAs overlapped a high-CLR region or lay within 5 kb. The number of high-CLR regions per scanned megabase was normalized to the within-sample mean across 2L, 2R, 3L, and 3R. Chromosome-wise circular permutations tested peak sharing. Overlap with lineage-specific MK candidates used the 15% derived-allele-frequency analysis after removal of shared polymorphisms and Fisher’s exact tests with Benjamini–Hochberg correction across five samples.

### Variant calling and reconstruction of population CDS sequences

For MK analyses, BCFtools v1.20 mpileup and call (-m -v) were applied to each initial coordinate-sorted BAM before deduplication and chromosome-class filtering. We retained biallelic SNPs with depth ≥20, at least three alternative reads on both strands, and alternative-allele fraction >0.05; repeats were not masked. The custom vcf2msa.py script introduced filtered SNP states into annotated CDSs, reverse-complemented reverse-strand alleles, represented missing genotypes by the reference allele, and excluded indels and multiallelic variants. CDSs with at least one SNP proceeded to representative-isoform and orthology filtering.

### Ortholog identification and alignment

We used annotations and proteins from *D. subpulchrella* RU_Dsub_v1.1, *D. suzukii* IsoJpt1.0, *D. biarmipes* RU_DBia_V1.1, and *D. melanogaster* Release 6 plus ISO1 MT. The longest protein represented each gene; ties were resolved deterministically by transcript and protein accession. Reciprocal best-hit orthologs were identified by bidirectional BLASTP between each focal and comparison species (E-value ≤1 × 10^-5^). Lowest E-value, then highest bit score and subject accession, determined the best hit; no identity or coverage threshold was added.

### McDonald–Kreitman test, proportion of adaptation α, and permutation

Following the MK-test workflow described previously (Durkin et al. 2021; Peng, Svetec, and Zhao 2022), orthologous CDSs were aligned with PRANK in codon mode with the -F option (Löytynoja and Goldman 2008) and analyzed with cmktest using the -c 0.05 option (Peng, Svetec, and Zhao 2022). We classified a gene as showing evidence of adaptive protein evolution when Fisher’s exact-test P < 0.01 and α > 0, where α = 1 − (Ds × Pn)/(Dn × Ps). Here, Pn and Ps are nonsynonymous and synonymous polymorphisms, and Dn and Ds are nonsynonymous and synonymous fixed differences. *D. suzukii* union candidates met this criterion in at least one population. To test whether lineage-specific candidate sets overlapped more than expected by chance, we used both a hypergeometric expectation and a power-matched permutation. If a and b are the candidate-set sizes and N is the number of genes tested in both lineages, the expected overlap is (a × b)/N. For the power-matched test, genes were divided into deciles of *D. subpulchrella* informative-site count (Pn + Ps + Dn + Ds), and *D. subpulchrella* status was permuted within deciles while *D. suzukii* status remained fixed. This controls for gene-to-gene differences in MK-test power. The mean of 2,000 permutations defined the expected overlap; one-sided P = (1 + permutations at least as large as observed)/2,001, with a minimum of approximately 0.0005. Genome-wide asymptotic α was estimated with custom scripts following (Messer and Petrov 2013), using the relationship between α and derived-allele frequency to reduce the contribution of slightly deleterious polymorphisms.

### Polarized (lineage-specific) MK tests

We polarized substitutions on the *D. subpulchrella* and *D. suzukii* lineages using *D. biarmipes* as an outgroup. Analyses were restricted to 13,001 one-to-one-to-one orthologs identified by reciprocal best hits among all three species on the major chromosomes. Bases were obtained from the PRANK codon alignments described above, and genes with inconsistencies between the aligned focal sequence and its reference genome were excluded. A callable codon was an aligned codon with unambiguous bases that passed the coverage, mapping, indel, and ancestral-state filters; the focal state was defined as the major pool allele. A substitution was assigned by parsimony to one lineage when the sister species and *D. biarmipes* shared the same base. Sites were excluded as ambiguous when this pattern did not identify a unique lineage or when the relevant states were missing or uncertain. For codons containing multiple differences, synonymous and nonsynonymous changes were averaged across possible mutational pathways.

Because the sister-species state was obtained from a single reference genome, polymorphism in that species could be misclassified as a fixed difference. We therefore removed a lineage-assigned substitution when its derived allele was detected in the other species using the allele and coverage filters described above. Substitutions assigned to *D. subpulchrella* were checked against the Kan, Sap, and Sap2 pools. Substitutions assigned to *D. suzukii* were checked against the *D. subpulchrella* pool. Sites that could not be evaluated in the other species were retained, and the *D. subpulchrella* analysis was repeated using Kan alone to assess sensitivity to the number of comparison pools.

The MK procedure described above was then repeated using only the polarized nonsynonymous and synonymous substitutions assigned to the focal lineage. Polymorphisms were analyzed at derived-allele-frequency thresholds of ≥15% in the primary analysis and ≥5% in the sensitivity analysis. The *D. suzukii* lineage was tested separately with each population; the union set included genes significant in at least one population, whereas the common-four-population set included genes significant in all four. Chromosome-arm estimates were calculated from reciprocal-best-hit gene pairs callable on both lineages, with confidence intervals obtained from 1,000 gene-bootstrap replicates.

For polymorphism-based measures of purifying selection, analyses were restricted to callable codons in one-to-one orthologs among *D. subpulchrella*, *D. suzukii*, and *D. biarmipes*, using the depth, indel, and ancestral-state filters described for the lineage-specific MK tests. Zero- and four-fold-degenerate sites were defined from the reference coding sequence. π_N_/π_S_ was calculated from π at zero- and four-fold sites after subsampling 20 reads per site and excluding alleles supported by only one read. Confidence intervals were obtained from 2,000 bootstrap replicates of 1-Mb blocks.

### Identification and functional characterization of genes with significant MK test

Analyses were performed separately with *D. subpulchrella* and *D. suzukii* as the focal species. For the *D. subpulchrella*-focal analysis, genes with significant MK tests were identified separately in comparisons with *D. suzukii*, *D. biarmipes*, and *D. melanogaster*. For the *D. suzukii*-focal analysis, genes with significant MK tests were identified separately for each of the four populations and each outgroup comparison. For a given outgroup, the union set comprised genes that had a significant MK test in at least one *D. suzukii* population, whereas the common 4 set comprised genes that had a significant MK test in all four populations.

### Power-matched enrichment tests

MK-test power was represented by the number of informative sites per gene, Pn + Ps + Dn + Ds. For the *D. suzukii* union and common-four-population sets, we used the maximum and minimum informative-site counts across populations, respectively. Background genes were divided into deciles of informative-site numbers. Within each decile, the number of genes with significant MK tests was held constant, and the expected overlap with each reference gene set was calculated from the exact hypergeometric distribution. Results are reported as the observed-to-expected fold enrichment and a one-sided *P*-value. Benjamini–Hochberg correction was applied across the relevant tests.

### Conversion to *D. melanogaster* FlyBase gene identifiers

Functional analyses were conducted using *D. melanogaster* FlyBase gene identifiers (FBgn). Focal-species transcript identifiers were converted to FBgn identifiers through the corresponding direct reciprocal best-hit relationship with *D. melanogaster*. The *D. subpulchrella*-focal gene sets were converted using the direct *D. subpulchrella–D. melanogaster* ortholog table, whereas the *D. suzukii*-focal gene sets were converted using the direct *D. suzukii–D. melanogaster* ortholog table. Duplicate FBgn identifiers resulting from the conversion were collapsed so that each *D. melanogaster* ortholog was represented once. Sensory gene sets were obtained from FlyBase Gene Groups for odorant receptors (FBgg0000097), gustatory receptors (FBgg0000079), ionotropic receptors (FBgg0000148), mechanosensory receptors (FBgg0001935), and pickpocket channels (FBgg0000201). The latter two groups were combined for the mechanosensory panel, with duplicate genes counted once (Fig. 3E).

For each enrichment analysis, the background consisted of all genes that were eligible for the corresponding MK comparison and that could be converted to an FBgn identifier. Thus, each target set was evaluated against its own analysis-specific background rather than against the complete *D. melanogaster* genome. For the *D. suzukii* union analysis, the background comprised genes eligible in at least one of the four populations. For the common4 analysis, the background was restricted to genes eligible in all four populations.

### Gene Ontology enrichment analysis

Gene Ontology enrichment analyses were performed using the DAVID Functional Annotation Tool (Sherman et al. 2026) with *D. melanogaster* selected as the species. FBgn identifiers for genes with a significant MK test were submitted as the target list, and the corresponding analysis-specific eligible gene set was supplied as the custom background. Separate analyses were performed for the *D. subpulchrella*-focal *D. subpulchrella–D. suzukii* comparison and for the union and common4 sets from the *D. suzukii*-focal *D. suzukii–D. subpulchrella* comparison. DAVID Functional Annotation Chart output was filtered at Benjamini-adjusted P < 0.05. Plots showed up to 10 terms per category, ranked by adjusted and then unadjusted P value; dot size indicated target-gene count and the x axis showed −log10 adjusted P.

### FlyAtlas2 tissue-enrichment analysis

FlyAtlas2 analysis assigned each *D. melanogaster* gene with maximum expression >1 TPM to its highest sex/stage–tissue category. One-sided hypergeometric tests across 33 categories used analysis-specific backgrounds; Benjamini–Hochberg FDR <0.05 defined significance.

### Comparison with previously identified targets of adaptive protein evolution

To evaluate whether genes showing evidence of positive selection in *D. subpulchrella* and *D. suzukii* overlapped with previously identified targets of adaptive protein evolution in other *Drosophila* species, we compared our MK-test results with the gene sets reported by Zhao and Begun (2017). Two reference sets were obtained from the supplementary tables of that study: 638 genes showing evidence of adaptive protein evolution in the *D. melanogaster*–*D. simulans* comparison, and 66 genes showing evidence of adaptive evolution in both the *D. melanogaster*–*D. simulans* and *D. hydei*–*D. mojavensis* comparisons.

Genes were matched between studies using *D. melanogaster* FlyBase gene identifiers (FBgn IDs). For each focal MK comparison, the analysis universe comprised genes with a valid MK-test result and an assigned D. melanogaster FBgn ortholog; membership in each Zhao and Begun reference set was then evaluated within this universe. When multiple focal transcripts mapped to the same FBgn ID, the transcript with the smallest MK-test P value was retained, with larger α and transcript identifier used as successive tie breakers.

In the primary comparison, genes were classified as having a significant MK test when the Fisher’s exact test P value was <0.01 and α was >0. Enrichment of Zhao and Begun genes among the genes with a significant MK test was tested separately for the *D. subpulchrella* sample and each of the four *D. suzukii* populations using one-sided Fisher’s exact tests. Expected overlap was calculated from the proportion of genes with a significant MK test in the corresponding set of tested and mapped genes, and fold enrichment was calculated as the observed overlap divided by the expected overlap. P values from the overlap tests were adjusted using the Benjamini–Hochberg procedure. Analyses using P <0.05 and BH FDR <0.05, in both cases with α >0, were also performed to assess sensitivity to the threshold for a significant MK test.

### Shared polymorphism between species

For each lineage-specific fixed difference identified in the polarized MK analysis, we asked whether the derived allele was polymorphic in the other species. We mapped *D. subpulchrella* coding sites to *D. suzukii* coordinates through the codon alignments and retained only sites for which the pool tables agreed on both reference bases. A fixed difference was classified as shared when the derived allele was present in the other species at a frequency of at least 5%, supported by at least three reads and at least one read on each strand. We also used thresholds of 1% and 10% to test sensitivity. We tested *D. subpulchrella* fixed differences against the Kan, Sap, and Sap2 *D. suzukii* pools, and fixed differences from each *D. suzukii* pool against the *D. subpulchrella* pool. We excluded Tok because it contains *D. subpulchrella* DNA. Sites missing from either pool table were also excluded; these represented 3.0–3.9% of *D. subpulchrella* and 7.6–7.7% of *D. suzukii* autosomal four-fold fixed differences.

To estimate the expected number of shared sites, we used nonfixed sites at which none of the 20 subsampled reads from the focal pool carried a derived allele. For each ancestral base *a* and alternative base *b*, *r^ab^* was the fraction of these sites at which the other pool carried *b* under the same filters. Rates were calculated separately for zero-fold and four-fold sites and pooled across chromosomes. We calculated the expected number of shared sites by multiplying the number of testable fixed differences for each ancestral-to-derived base change by its corresponding background rate and then summing across all 12 possible nucleotide changes. We report the ratio of observed to expected shared sites.

### Transposable element insertion-frequency analysis

Population frequencies of transposable element (TE) insertions were estimated for the *D. subpulchrella* sample and four *D. suzukii* populations (Kan, Sap, Sap2, and Tok) using PoPoolationTE2 v1.10.03 (Kofler, Gómez-Sánchez, and Schlötterer 2016). We used the published DSu-TE transposable element database from (Mérel et al. 2021). The complete library of 3,975 sequences was used to mask each species’ reference assembly with RepeatMasker and RMBlast. For insertion calling, sequences shorter than 500 bp were excluded, leaving 2,960 TE sequences. These were appended to the corresponding masked reference assembly to construct a species-specific TE-merged reference. The PoPoolationTE2 hierarchy was derived from the published TE annotation, retaining its family assignments.

The two mates of each paired-end library were mapped separately to the appropriate TE-merged reference using BWA-SW, and pairing information was restored with PoPoolationTE2’s se2pe module. A physical pileup was generated separately for *D. subpulchrella* and jointly for the four *D. suzukii* populations, using a minimum mapping quality of 15. Reads were not downsampled. TE insertion signatures were identified independently within each sample using identifySignatures in separate mode with a minimum average TE-support count of two; the default median-based window and valley settings were used. Insertion frequencies were estimated with the frequency module. Signatures were then filtered using minimum coverage of 10, maximum other-TE count of two, and maximum structural-variant count of two. Forward and reverse signatures were paired with pairupSignatures using the distance range −200 to 300 bp. The filtered insertion records were used for the primary frequency distributions, while unfiltered records were retained for comparison. Each resulting insertion record was counted once; unpaired forward- or reverse-side signatures were retained as single-sided records rather than treated as confirmed two-sided insertions.

### Gene duplication

We aligned 59,235 proteins from *D. melanogaster*, *D. biarmipes*, *D. subpulchrella*, and *D. suzukii* IsoJpt1.0 against the four assemblies with miniprot v0.13-r248 (-p 0.4 -N 50 --outn=50 --outs=0.4 --outc=0.3), omitting each protein’s source assembly to include unannotated genes. We retained all *D. melanogaster* proteins; others had to cover ≥50% of their best *D. melanogaster* hit and be ≤1.5 times its length. Alignments had to cover ≥50% of the query. We discarded alignments spanning at least two separate alignments that each covered ≥80% of their query, which often joined adjacent tandem paralogs.

We processed alignments as follows: an alignment joined a locus if it overlapped the locus’s best alignment by ≥50% of the shorter span; otherwise, it formed a new locus. Because overlap was calculated from alignment spans rather than exons, a copy within an intron of a larger same-strand gene was merged into that gene’s locus, which was manually checked later. A locus was intact if a protein assigned to the same *D. melanogaster* gene covered ≥80% of its length without a frameshift or in-frame stop.

We normalized mean exon depth to the median at strict single-copy loci, separately for autosomes and the X chromosome. One represents one haploid copy; assembly duplicates and collapsed copies should therefore have approximately 0.5 and 2 times the normal depth. Per-copy standard deviation, estimated as the 10th–90th percentile range divided by 2.563, was 0.08 for the *D. subpulchrella* pool, 0.07 for its reference strain, and 0.10 for the median across *D. suzukii* pools. Gene or group copy number was the sum of normalized locus depths.

### Paralog groups and high-confidence changes

*D. melanogaster* genes whose proteins shared ≥40% amino-acid identity across ≥60% of both sequences were grouped, yielding 11,277 paralog groups. We evaluated changes by group because tandem copies can be assigned to different paralogs across species. We excluded replication-dependent histone genes and families with loci mainly within transposable-element annotations in at least five sequences.

A high-confidence difference required the same directional difference between *D. subpulchrella* and both *D. suzukii* assemblies; *D. subpulchrella* pool and reference-strain depth estimates ≥0.5 copies from the median *D. suzukii* estimate in that direction; and support from at least three of four *D. suzukii* pools. We assigned the lineage from the *D. biarmipes* count. Because only one *D. subpulchrella* assembly was available, a lower count in that species also required the same count in *D. biarmipes*. A shared-branch change required the same locus count in *D. subpulchrella* and both *D. suzukii* assemblies, and a *D. biarmipes* count that matched *D. melanogaster* but differed from both focal species.

### Duplication mechanisms

The ancestral reference was IsoJpt1.0 for *D. subpulchrella* gains, *D. subpulchrella* for *D. suzukii* gains, and *D. biarmipes* for shared gains. Local synteny comprised the *D. melanogaster* identities of the five nearest loci on each side. We matched loci one-to-one to the reference using at least two shared flanking genes. Unmatched loci were new copies; the nearest matched locus of the same gene was the putative parent. Gains were tandem if within 50 kb of an ancestral copy, retroposed if elsewhere and intronless while the parent contained an intron, and dispersed if both loci were on assembled chromosomes and neither criterion applied. Gains involving unplaced scaffolds were unresolved.

### Pseudogenization

For candidate pseudogenes, frameshifts and premature stops were called from miniprot alignments, excluding those within 10 nt of an intron boundary, compensated by a second frameshift within 30 nt, in the first or last 10% of the protein, absent from an alternative alignment with ≥90% of the best score, or not derived relative to intact copies in *D. biarmipes* and the sister species. Derived status was tested by local alignment of ±90 nt (Biopython v1.88), requiring a non-triplet length difference for frameshifts and a sense codon in the intact copy for stops. Frequencies were estimated from deduplicated reads (MAPQ ≥20); for frameshifts, reads with a non-triplet indel or ≥5-nt soft clip within 30 nt supported the alternative allele, and spanning reads lacking both supported the assembly allele. Mutations required frequencies ≥0.80 (frameshifts) or ≥0.90 (stops) in the *D. subpulchrella* pool with reference-strain agreement, or in ≥3 of 4 *D. suzukii* pools (none <0.50).

## Data availability

Raw sequencing reads generated in this study are deposited in NCBI BioProject under accession numbers PRJNA1564268 and PRJNA858076. *D. biarmipes* raw reads are available under SRA accessions SRR20215436 (HiFi) and SRR20219023–SRR20219026 (RNA-seq). Reference genomes we generated and published population genomic datasets used in this study are available under the accessions listed in Supplementary Table S3 as well in the main text. The supplemental data are in GitHub https://github.com/LiZhaoLab/subpulchrella-suzukii-biarmipes-genomics.

## Code availability

Custom scripts used for this work can be found at https://github.com/LiZhaoLab/subpulchrella-suzukii-biarmipes-genomics.

## Acknowledgements

We thank all members of the Zhao lab for helpful discussions and technical feedback. We also thank the Vertebrate Genome Laboratory at Rockefeller University for assistance with sequencing. We thank The Rockefeller University High Performance Computing (HPC) Center for the support in computation.

## Author contributions

A.S., L.Z., and N.S. designed the study. A.S. performed most analyses with input from L.Z. J.P. and N.S. contributed to the evolutionary analyses. A.G., E.D.J., N.S., and the Vertebrate Genome Laboratory contributed to generating the *D. biarmipes* reference genome, with Y.T. polishing the assembly and N.S. providing supervision. A.T. contributed to field collections, strain establishment and maintenance, and research supervision. A.S. and L.Z. wrote the manuscript with input from all authors.

## Supplementary Figures

Figure S1. Genome assembly and annotation characteristics of *D. suzukii* (Dsuz_RU_1.0: GCF_037355615.1), *D. subpulchrella*, and *D. biarmipes*.

Figure S2. Genome-wide patterns of genetic variation in four Japanese *D. suzukii* populations.

Figure S3. Genome-wide population differentiation among four Japanese *D. suzukii* populations.

Figure S4. Additional selective-sweep regions in *D. suzukii* and *D. subpulchrella*.

Figure S5. Overlap of MK-positive genes, shared fixed differences, and tissue enrichment. Figure S6. Estimated frequencies of TE-insertion candidates in pooled samples.

## Supplementary Tables

Table S1. Genome assembly and annotation statistics for *D. biarmipes*, *D. suzukii*, and *D. subpulchrella*.

Table S2. Collection information for the 47 *D. subpulchrella* strains in the Pool-seq sample.

Table S3. Pooled-sequencing samples.

Table S4. Population genomic diversity and differentiation in *D. subpulchrella* and four Japanese *D. suzukii* populations.

Table S5. Neutral-site diversity and estimated effective population sizes in *D. subpulchrella* and four Japanese *D. suzukii* populations.

Table S6. Inversions polymorphic in the *D. subpulchrella* pool.

Table S7. Unpolarized McDonald–Kreitman test results for *D. subpulchrella* and four Japanese *D. suzukii* populations.

Table S8. Reciprocal unpolarized McDonald–Kreitman candidate comparison. Table S9. Lineage-specific McDonald–Kreitman tests.

Table S10. GO enrichment of unpolarized MK-positive genes.

Table S11. Tissue enrichment of unpolarized MK-positive genes.

Table S12. Overlap with genes under adaptive protein evolution in other *Drosophila* lineages.

## Supplementary Data

Supplementary Data 1. Lineage-specific McDonald–Kreitman tests for each gene.

Supplementary Data 2. Candidate genes for lineage-specific adaptive protein evolution, and divergence and polymorphism components of functional categories.

Supplementary Data 3. High-confidence gene copy-number changes and pseudogenizations in the *D. suzukii* species subgroup.

