## Supplementary figures for "A *Drosophila biarmipes* genome enables lineage-specific population genomics of *D. subpulchrella* and *D. suzukii*"

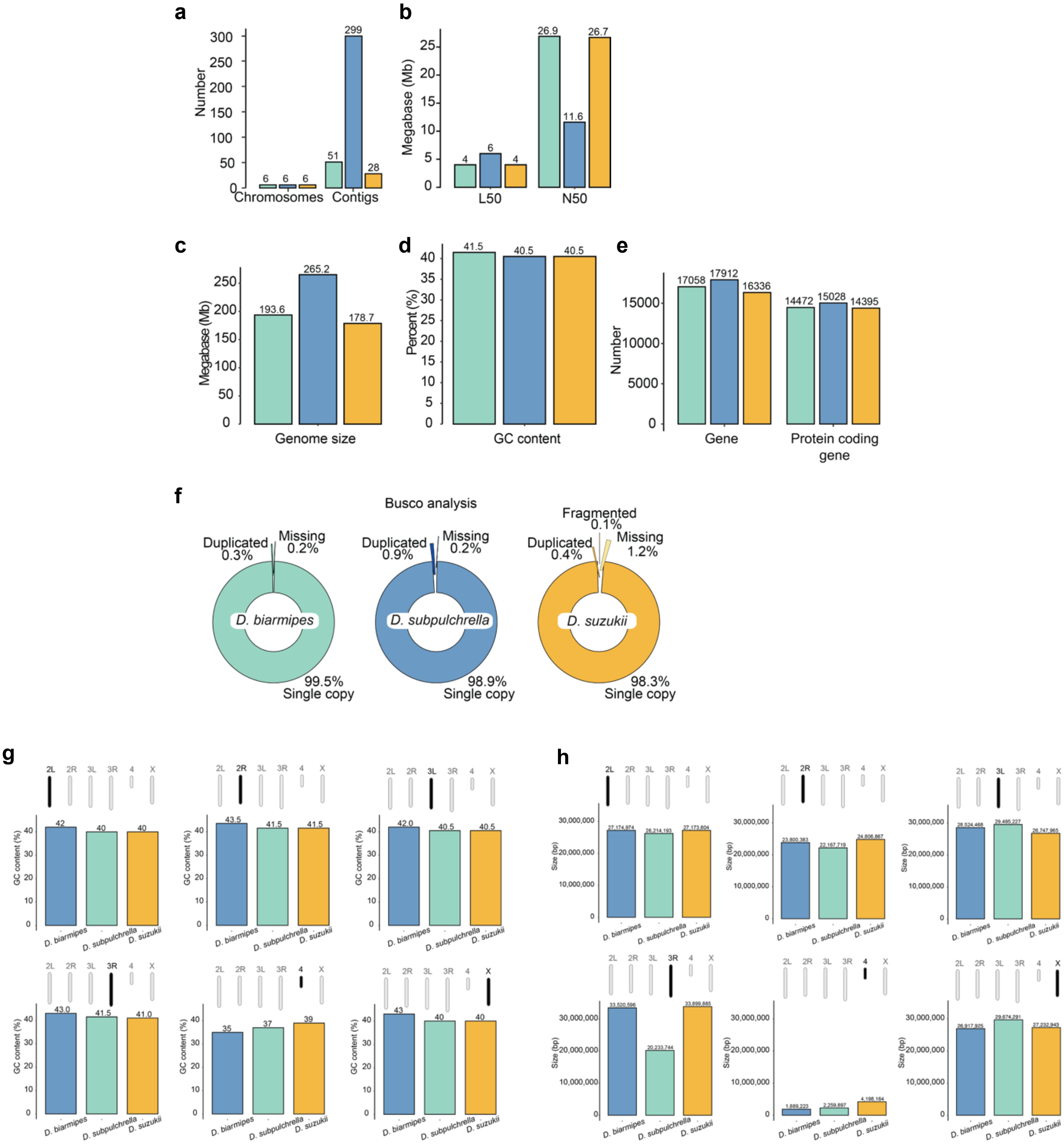


**Fig. S1. Genome assembly and annotation characteristics of *D. suzukii* (Dsuz_RU_1.0: GCF_037355615.1), *D. subpulchrella*, and *D. biarmipes*.** (a) Numbers of chromosome-scale sequences and contigs. (b) Assembly L50 and N50. (c) Total assembly size. (d) Genome-wide GC content. (e) Total numbers of annotated genes and protein-coding genes. (f) BUSCO assessment, showing the proportions of complete single-copy, complete duplicated, fragmented, and missing orthologs. (g) GC content and (h) sequence length of chromosomes or chromosome arms 2L, 2R, 3L, 3R, 4, and X. The chromosome or arm represented in each subplot is highlighted in black in the schematic above it. Species colors are consistent across panels.

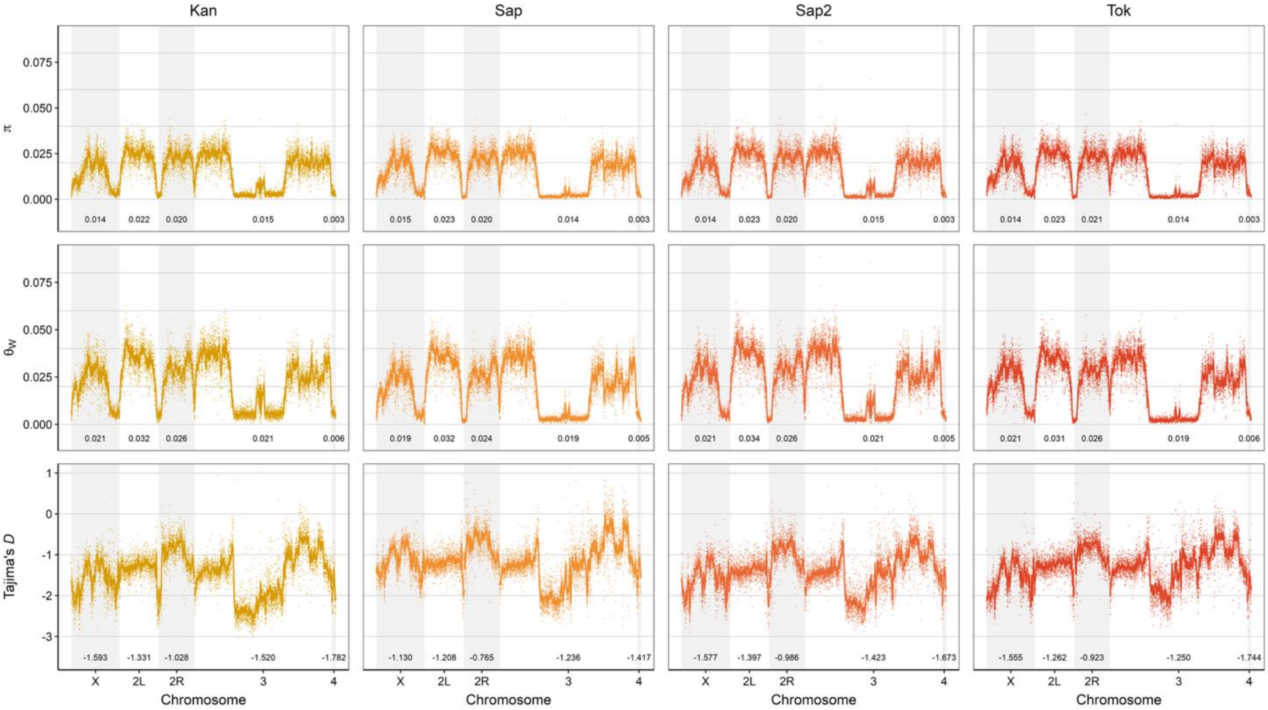


**Fig. S2. Genome-wide patterns of genetic variation in four Japanese *D. suzukii* populations.** Nucleotide diversity (π), Watterson’s θ (θW), and Tajima’s D are shown for Kan, Sap, Sap2, and Tok. Points represent estimates from nonoverlapping 20-kb windows, and solid lines show centered rolling means of 25 windows (nominally 500 kb), calculated independently within each chromosome. A common y-axis scale is used across populations for each statistic. Alternating background shading distinguishes chromosomes. Numbers beneath each chromosome indicate the arithmetic mean of valid window estimates for the corresponding statistic.

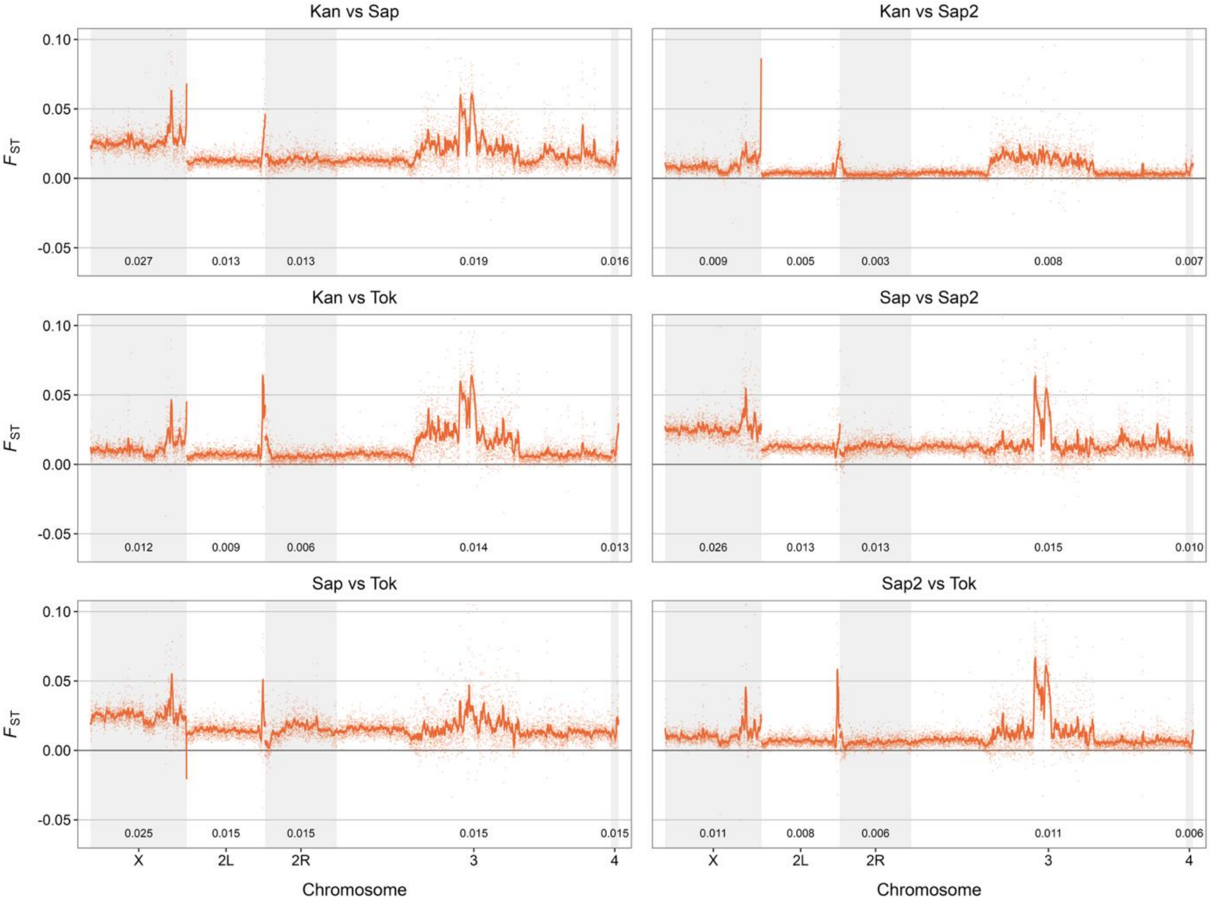


**Fig. S3. Genome-wide population differentiation among four Japanese *D. suzukii* populations.** Pairwise $F_{ST}$ profiles are shown for all six comparisons among Kan, Sap, Sap2, and Tok. Points represent finite estimates from nonoverlapping 20-kb windows, and solid lines show centered rolling means of 25 windows (nominally 500 kb), calculated independently within each chromosome. A common y-axis scale is used across all panels. Raw-window estimates outside the displayed range are omitted from view but retained in all calculations. Alternating background shading distinguishes chromosomes. Numbers beneath each chromosome indicate the arithmetic mean of finite window estimates.

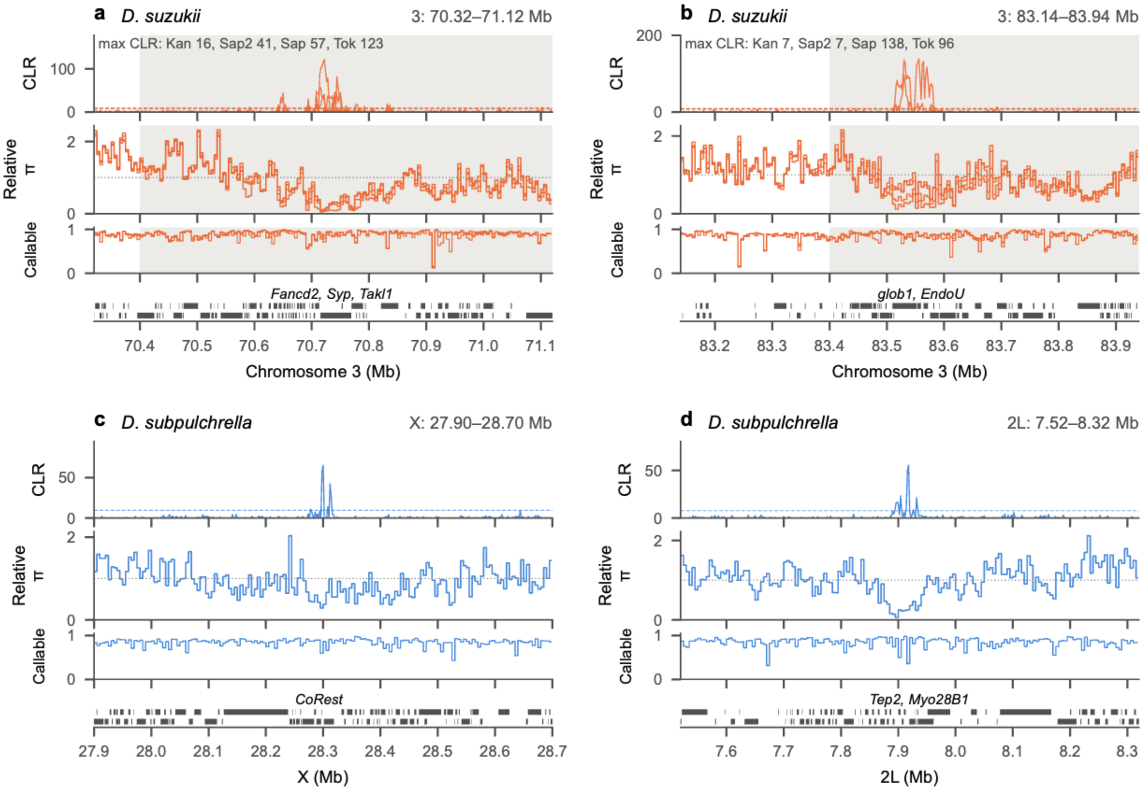


**Fig. S4. Additional selective-sweep regions in *D. suzukii* and *D. subpulchrella*. (a, b)** Two regions on *D. suzukii* chromosome 3. Orange curves represent the four populations; maximum CLR values are listed above each panel. **(c, d)** Regions on the *D. subpulchrella* X chromosome near *CoRest* (c) and chromosome arm 2L near *Tep2* and *Myo28B1* (d). Tracks show the SweepFinder2 composite likelihood ratio (CLR), relative nucleotide diversity ($\pi$), callable-site fraction, and annotated gene positions. Dashed horizontal lines indicate sample-specific CLR thresholds; dotted lines indicate relative $\pi = 1$. Selected genes are labeled, and genomic coordinates are shown in megabases.

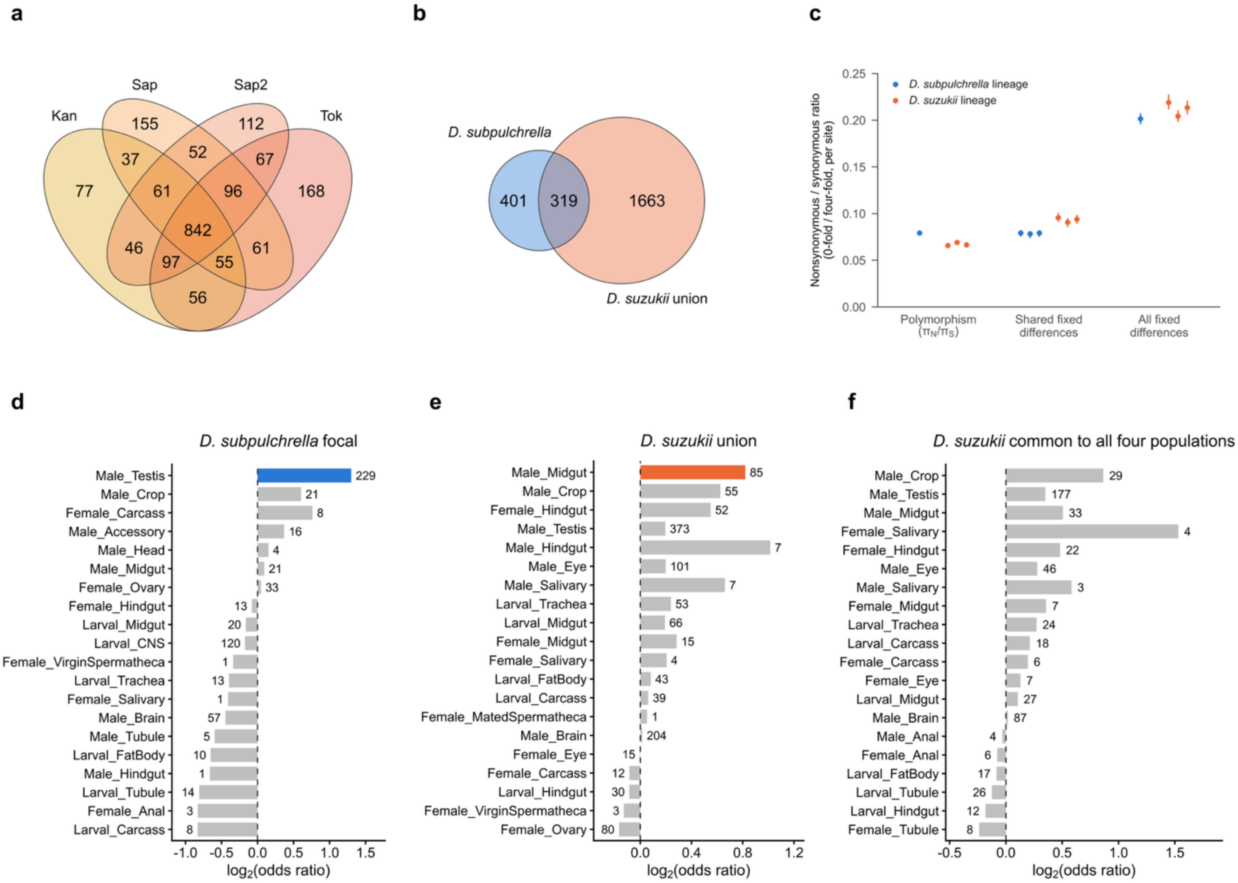


**Fig. S5. Overlap of MK-positive genes, shared fixed differences, and tissue enrichment. (a)** Overlap among unpolarized MK-positive genes identified in the four *D. suzukii* populations using *D. subpulchrella* to estimate divergence. **(b)** Overlap between *D. subpulchrella* MK-positive genes and the union of MK-positive genes from the four *D. suzukii* populations in reciprocal unpolarized comparisons. Numbers in the Venn diagrams indicate genes unique to or shared among sets. **(c)** Autosomal ratios of 0-fold to four-fold variation for polymorphism ($\pi N/\pi S$), shared fixed differences, and all lineage-specific fixed differences. Blue denotes *D. subpulchrella* and orange denotes *D. suzukii* (Kan, Sap, and Sap2). The three *D. subpulchrella* shared-difference estimates use Kan, Sap, and Sap2, respectively. Tok was excluded because of *D. subpulchrella* contamination. Error bars indicate 95% confidence intervals from 100 gene-bootstrap replicates. **(d–f)** FlyAtlas2 tissue enrichment of unpolarized MK-positive genes in the *D. subpulchrella*-focal set (d), the *D. suzukii* union (e), and the set common to all four *D. suzukii* populations (f). Bars show $\log_2$ odds ratios for the 20 displayed tissue categories. Colored bars indicate FDR $< 0.05$; gray bars indicate FDR $\geq 0.05$. Numbers beside bars indicate MK-positive gene counts.

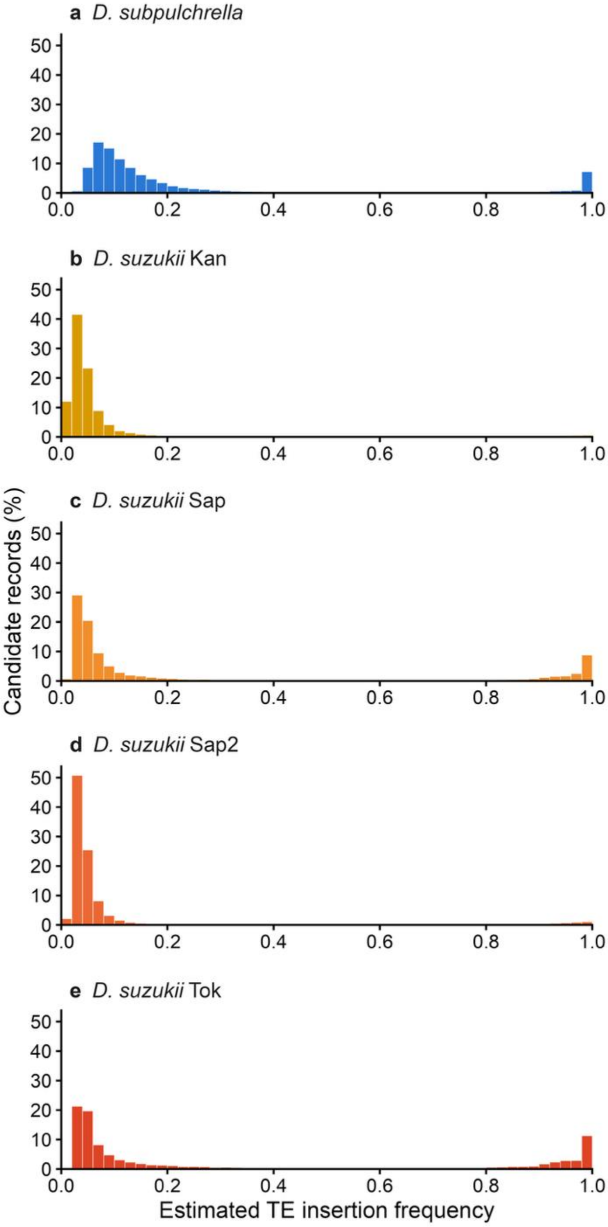


**Fig. S6. Estimated frequencies of TE-insertion candidates in pooled samples.** Frequency distributions are shown for *D. subpulchrella* (a) and the four *D. suzukii* populations: Kan (b), Sap (c), Sap2 (d), and Tok (e). Bars show the percentage of positive-frequency, filtered PoPoolationTE2 candidate records in bins of width 0.02; percentages sum to 100% within each sample. Paired forward–reverse and single-sided signatures are included; single-sided records are retained as candidates rather than confirmed insertions. The excess of low-frequency candidates in Kan and Sap2 may partly reflect library artifacts involving same-strand read pairs.
