## Supplementary material for "A *Drosophila biarmipes* genome enables lineage-specific population genomics of *D. subpulchrella* and *D. suzukii*": Table S3

**Table S3. Pooled-sequencing samples.**

| **Sample** | **Locality** | **Collected** | **Source** | **BioSample** | **Platform, read length** | **Tissue** | **Haploid n (autosomes / X)** | **Same-strand read pairs (%)** | **DNA of the other species** |
| --- | --- | --- | --- | --- | --- | --- | --- | --- | --- |
| *D. subpulchrella* | Japan, several localities (mainly Narusawa, Yamanashi) | several years (Table S2) | this study | PRJNA1564268 | NovaSeq, 150 bp paired-end | whole body, 47 females | 94 / 94 | 0.02 | none detected (*D. suzukii*-like reads ≤ 0.17%) |
| *D. suzukii* Kan | Kanazawa | 2019-10 | Feng et al. 2024 | SAMN35121995 | NovaSeq 6000, 151 bp | whole body | 424 / 241 | 12.50 | not detected |
| *D. suzukii* Sap | Sapporo | 2014-07 | Olazcuaga et al. 2020 | SAMN13016636 | HiSeq 2500, 125 bp | thorax | 100 / 54 | 0.25 | not detected |
| *D. suzukii* Sap2 | Sapporo | 2019-08 | Feng et al. 2024 | SAMN35121996 | NovaSeq 6000, 151 bp | whole body | 302 / 175 | 4.06 | not detected |
| *D. suzukii* Tok | Tokyo | 2016-06 | Olazcuaga et al. 2020 | SAMN13016637 | HiSeq 2500, 125 bp | thorax | 100 / 90 | 0.17 | about 1.7% *D. subpulchrella* DNA |

Haploid sample sizes are those used in all analyses. Same-strand read pairs are pairs in which both reads map to the same strand (FF or RR orientation), measured in the bwa insert-size step of the read standardization; values above 1% indicate a library artefact that can affect the detection of transposable-element insertions. Other-species DNA was estimated from diagnostic sites between the two species (Methods).
