## Supplementary material for "A *Drosophila biarmipes* genome enables lineage-specific population genomics of *D. subpulchrella* and *D. suzukii*": Table S6

**Table S6. Inversions polymorphic in the *D. subpulchrella* pool.**

| **Arm** | **Call (junction; resolution; filter)** | **Left breakpoint** | **Right breakpoint** | **Length (Mb)** | **Pool, read pairs** | **Pool, split reads** | **Reference strain, read pairs; split reads** | **Distance to synteny boundary, *D. suzukii* (kb)** | **Distance to synteny boundary, *D. biarmipes* (kb)** | **SNPs at the junction frequency, inside vs random intervals** | **SNPs at the junction frequency, near breakpoints** |
| --- | --- | --- | --- | --- | --- | --- | --- | --- | --- | --- | --- |
| X | 3′–3′ (precise; PASS) | 9,926,301 | 16,507,370 | 6.58 | 39 / 21 (0.65) | 26 / 19 (0.58) | 0 / 49; 0 / 39 | 0.5 / 4.9 | 0.1 / 4.9 | 6.7% vs 5.9% (P = 0.032) | 6.2% (P = 0.3) |
| X | 5′–5′ (precise; PASS) | 9,928,271 | 16,512,084 | 6.58 | 28 / 16 (0.64) | 22 / 10 (0.69) | 0 / 59; 0 / 58 | 1.1 / 1.5 | 0.0 / 0.1 | 7.4% vs 7.1% (P = 0.092) | 7.1% (P = 0.52) |
| X | Both junctions, summed | – | – | – | 67 / 37 (0.64) | 48 / 29 (0.62) | – | – | – | – | – |
| 3L | 5′–5′ (precise; PASS) | 9,965,340 | 27,321,995 | 17.36 | 32 / 36 (0.47) | 8 / 47 (0.15) | 0 / 48; 0 / 41 | 0.8 / 0.3 | 0.3 / 1.1 | 15.9% vs 15.7% (P = 0.043) | 17.3% (P = 0.009) |
| 3L | 3′–3′ (precise; PASS) | 9,966,310 | 27,321,288 | 17.35 | – | 15 / 48 (0.24) | 0 / 0; 0 / 53 | 0.2 / 0.2 | 0.6 / 0.4 | 8.6% vs 8.6% (P = 0.91) | 7.6% (P = 0.97) |
| 3L | Both junctions, summed | – | – | – | 32 / 36 (0.47) | 23 / 95 (0.19) | – | – | – | – | – |
| 2R | 3′–3′ (imprecise; PASS) | 16,050,253 | 16,291,543 | 0.24 | 5 / 34 (0.13) | – | 2 / 45 | 2.1 / 5.0 | 2.1 / 5.5 | – | – |
| 2R | 3′–3′ (precise; LowQual) | 16,050,306 | 16,285,922 | 0.24 | – | 6 / 18 (0.25) | 0 / 0; 0 / 31 | 2.2 / 0.6 | 2.2 / 2.3 | 9.5% vs 8.7% (P = 0.075) | 9.5% (P = 0.075) |
| 2R | 5′–5′ (imprecise; PASS) | 16,050,371 | 16,291,062 | 0.24 | 7 / 42 (0.14) | – | 3 / 49 | 2.3 / 4.5 | 2.2 / 6.0 | – | – |
| 2R | 5′–5′ (imprecise; PASS) | 16,052,460 | 16,287,188 | 0.23 | 10 / 72 (0.12) | – | 0 / 60 | 4.3 / 0.7 | 4.3 / 3.6 | 18.2% vs 18.4% (P = 0.54) | 18.2% (P = 0.54) |
| 2R | 3′–3′ (imprecise; PASS) | 16,053,002 | 16,292,478 | 0.24 | 12 / 81 (0.13) | – | 1 / 55 | 4.9 / 5.9 | 4.9 / 4.6 | 17.5% vs 17.6% (P = 0.56) | 17.5% (P = 0.56) |
| 2R | 3′–3′ (imprecise; PASS) | 16,053,586 | 16,286,410 | 0.23 | 4 / 29 (0.12) | – | 0 / 49 | 5.5 / 0.1 | 5.4 / 2.8 | 18.5% vs 18.5% (P = 0.47) | 18.5% (P = 0.47) |
| 2R | 5′–5′ (imprecise; PASS) | 16,059,271 | 16,294,900 | 0.24 | 6 / 34 (0.15) | – | 0 / 52 | 0.9 / 8.4 | 1.1 / 2.2 | 14.3% vs 14.7% (P = 0.72) | 14.3% (P = 0.72) |
| 2R | 3′–3′ (imprecise; PASS) | 16,060,537 | 16,294,730 | 0.23 | 11 / 64 (0.15) | – | 0 / 54 | 0.3 / 8.2 | 0.1 / 2.3 | 14.8% vs 15.3% (P = 0.72) | 14.8% (P = 0.72) |
| 2R | 5′–5′ (imprecise; PASS) | 16,060,700 | 16,294,451 | 0.23 | 21 / 58 (0.27) | – | 0 / 48 | 0.5 / 7.9 | 0.3 / 2.6 | 8.9% vs 8.2% (P = 0.11) | 8.9% (P = 0.11) |
| 2R | 3′–3′ (imprecise; LowQual) | 16,061,554 | 16,299,838 | 0.24 | 8 / 74 (0.10) | – | 0 / 48 | 1.4 / 13.3 | 1.1 / 2.8 | 22.6% vs 22.5% (P = 0.46) | 22.6% (P = 0.46) |

Delly inversion calls at three loci supported by genome alignments with *D. suzukii* and *D. biarmipes*. Coordinates refer to RU_Dsub_v1.1 (X, NC_050613.1; 3L, NC_050612.1; 2R, NC_050611.1). The 3′–3′ and 5′–5′ entries are the two breakpoint junctions expected for an inversion. Precise calls are supported by reads spanning the breakpoint; imprecise calls rely on discordant read pairs. PASS and LowQual are Delly confidence labels. Pool values show supporting/reference reads, followed by the estimated frequency of the non-reference, ancestral arrangement in parentheses. “Both junctions, summed” gives the X- and 3L-inversion frequencies reported in the text. Reference-strain values show supporting/informative read pairs and split reads. Distance is the separation, in kilobases, between each breakpoint and the nearest boundary of a conserved alignment block. Reversing each candidate segment restored alignment with both comparison species, and all six breakpoints were assigned to the *D. subpulchrella* lineage. SNP values compare the fraction of variants near the estimated inversion frequency with 1,000 matched random intervals. A dash indicates that this test was omitted because the reference strain had more than one supporting read. The ten overlapping 2R calls likely represent a single inversion.
