## Supplementary material for "A *Drosophila biarmipes* genome enables lineage-specific population genomics of *D. subpulchrella* and *D. suzukii*": Table S9

**Table S9. Lineage-specific McDonald–Kreitman (MK) tests.**

| **Lineage (polymorphism data)** | **Testable fixed positions** | **Shared (removed)** | **Genes, DAF ≥ 15%** | **Genes, DAF ≥ 5%** | **Pn** | **Ps** | **Dn** | **Ds** | **Pn/Ps** | **Dn/Ds** | **pN/pS** | **dN/dS** | **α (95% CI)** | **Asymptotic α (95% CI)** | **α without removal (95% CI)** |
| --- | --- | --- | --- | --- | --- | --- | --- | --- | --- | --- | --- | --- | --- | --- | --- |
| *D. subpulchrella* | 145,522 | 40,303 (27.7%) | 9,704 / 1,010 / 712 | 10,101 / 1,186 / 882 | 55,328 | 259,207 | 43,683 | 59,346 | 0.213 | 0.736 | 0.0663 | 0.229 | 0.710 (0.700–0.719) | 0.703 (0.691–0.713) | 0.615 (0.604–0.626) |
| *D. suzukii* Kan | 114,737 | 21,027 (18.3%) | 9,375 / 933 / 598 | 9,768 / 1,150 / 840 | 61,700 | 330,084 | 37,733 | 57,856 | 0.187 | 0.652 | 0.0580 | 0.202 | 0.713 (0.703–0.724) | 0.694 (0.651–0.705) | 0.670 (0.659–0.680) |
| *D. suzukii* Sap | 119,647 | 21,903 (18.3%) | 9,583 / 934 / 553 | 10,035 / 1,033 / 671 | 63,257 | 342,780 | 38,172 | 61,405 | 0.185 | 0.622 | 0.0573 | 0.193 | 0.703 (0.693–0.713) | 0.682 (0.671–0.692) | 0.657 (0.646–0.668) |
| *D. suzukii* Sap2 | 116,161 | 21,354 (18.4%) | 9,437 / 946 / 547 | 9,801 / 1,146 / 800 | 61,994 | 337,103 | 37,819 | 58,830 | 0.184 | 0.643 | 0.0571 | 0.200 | 0.714 (0.703–0.724) | 0.695 (0.685–0.705) | 0.669 (0.658–0.680) |
| *D. suzukii* Tok | 110,779 | 20,817 (18.8%) | 9,378 / 920 / 567 | 9,776 / 1,054 / 697 | 63,010 | 337,661 | 36,047 | 55,914 | 0.187 | 0.645 | 0.0580 | 0.200 | 0.711 (0.700–0.720) | 0.694 (0.682–0.705) | 0.665 (0.654–0.675) |

Fixed differences were assigned to the *D. subpulchrella* or the *D. suzukii* lineage by parsimony with *D. biarmipes* as the outgroup. A fixed difference was removed when the derived base was present in the pool of the other species (shared); testable positions had a callable site in that pool. Genes: tested / significant MK test (P < 0.01 and α > 0) / BH FDR < 0.05 and α > 0, at a derived-allele frequency (DAF) of at least 15% or 5%. Pn, Ps, Dn and Ds are sums over tested genes at DAF ≥ 15%; Dn/Ds and Pn/Ps are ratios of counts; pN/pS and dN/dS are per-site ratios (Nei–Gojobori sites). α = 1 − (Ds·Pn)/(Dn·Ps), with 95% CI from 1,000 gene bootstraps; asymptotic α with 95% CI from 500 gene bootstraps. The last column gives α before shared sites were removed. The JP-Kan asymptotic interval has a low lower bound, probably from degenerate fits in a few bootstrap replicates.
