## Supplementary material for "A *Drosophila biarmipes* genome enables lineage-specific population genomics of *D. subpulchrella* and *D. suzukii*": Table S12

**Table S12. Overlap with genes under adaptive protein evolution in other *Drosophila* lineages.**

| **Reference set** | **Focal sample** | **Testable reference genes** | **Overlap** | **Fold** | **BH-adjusted P** | **Power-matched expectation** | **Power-matched fold** | **Power-matched BH-adjusted P** | **Median informative sites** |
| --- | --- | --- | --- | --- | --- | --- | --- | --- | --- |
| 638-gene set | *D. subpulchrella* | 601 | 93 | 2.66 | 4.3 × 10^-18^ | 44.6 | 2.08 | 7.2 × 10^-12^ | 81 / 61 |
| 66-gene set | *D. subpulchrella* | 64 | 20 | 5.37 | 4.3 × 10^-10^ | 6.8 | 2.94 | 4.9 × 10^-6^ | 134 / 62 |
| 638-gene set | *D. suzukii* (Kan) | 596 | 124 | 1.93 | 2.7 × 10^-13^ | 81.4 | 1.52 | 2.5 × 10^-7^ | 78 / 60 |
| 66-gene set | *D. suzukii* (Kan) | 64 | 26 | 3.77 | 8.1 × 10^-10^ | 12.5 | 2.08 | 4.8 × 10^-5^ | 138 / 60 |
| 638-gene set | *D. suzukii* (Sap) | 598 | 146 | 2.15 | 1.9 × 10^-19^ | 86.7 | 1.68 | 1.1 × 10^-11^ | 85 / 64 |
| 66-gene set | *D. suzukii* (Sap) | 64 | 26 | 3.58 | 2.2 × 10^-9^ | 13.0 | 2.00 | 8.5 × 10^-5^ | 140 / 65 |
| 638-gene set | *D. suzukii* (Sap2) | 598 | 133 | 1.93 | 2.9 × 10^-14^ | 87.2 | 1.53 | 7.7 × 10^-8^ | 81 / 62 |
| 66-gene set | *D. suzukii* (Sap2) | 64 | 26 | 3.53 | 2.6 × 10^-9^ | 13.3 | 1.96 | 1.0 × 10^-4^ | 140 / 63 |
| 638-gene set | *D. suzukii* (Tok) | 597 | 145 | 2.01 | 4.7 × 10^-17^ | 90.6 | 1.60 | 5.5 × 10^-10^ | 81 / 63 |
| 66-gene set | *D. suzukii* (Tok) | 64 | 24 | 3.11 | 1.5 × 10^-7^ | 13.8 | 1.75 | 1.5 × 10^-3^ | 138 / 64 |

Reference sets from Zhao and Begun (2017): 638 genes in the *D. melanogaster*–*D. simulans* comparison and 66 genes in both that comparison and the *D. hydei*–*D. mojavensis* comparison. Unpolarized MK tests (P < 0.01 and α > 0). Fold enrichment with one-sided Fisher’s exact test (BH correction over the ten tests), and power-matched fold enrichment, in which the expected overlap holds the number of significant genes fixed within deciles of informative sites (exact convolution of hypergeometric distributions; BH over the ten tests). Last column: median number of informative sites of reference-set genes / other genes.
